# Singularity of the midbrain motor outflow

**DOI:** 10.64898/2026.12.10.772836

**Authors:** Margaux Sivori, Maïlys Ayerdi, Zoubida Chettouh, Adam Bakkouri, Priscilla Thomas-Lopes, Pierre David, Glenda Comai, Jean-François Brunet

## Abstract

The vertebrate eye is equipped with two kinds of muscles: extrinsic, for its spatial orientation, and intrinsic, for setting the size of the pupil and the curvature of the lens. For the most part, these muscles are controlled by motoneurons located in the midbrain, which have traditionally been likened to other effectors of the vertebrates: motoneurons that control directly the extrinsic muscles are commonly placed in the “somatic” category (like spinal cord motoneurons); those that control intrinsic muscles indirectly, via the ciliary ganglion, are understood as the rostral outpost of the « parasympathetic » outflow. Here we show that these classifications are at odds with cell identities: genetic dependencies and transcriptional signatures place together direct and indirect motoneurons of the midbrain in a unique class of efferents, distinct from those in the hindbrain and spinal cord. We also show that the ciliary ganglion which, unlike other autonomic ganglia of the head, arises in the head mesenchyme independently of its afferent nerve, displays a genetic signature that sets it apart from all other autonomic ganglia in the body. Thus, the advent of visual function in vertebrates relied on the emergence of entirely novel classes of central and peripheral efferent neurons.

**Significance Statement:** For more than a century, the midbrain motoneurons to the extrinsic muscles of the eye have been considered spinal-like, and the preganglionic and ganglionic neurons of the midbrain autonomic outflow to its intrinsic muscles as “parasympathetic”. Here we show that all these neurons are developmentally and genetically unaffiliated to any other, in line with their unique (visual) function. These data establish the midbrain motor outflow, including its “autonomic” component, as one of three divisions of the motor system of the vertebrates (alongside the spinal and hindbrain outflows), defined by genetics as well as physiology.

## Introduction

The harmonious function of the eye depends on its capacity to rotate in three dimensions for selection or stabilization of parts of the visual environment, to regulate the amount of light that hits the retina, and to focus images on it. These activities are enabled by two types of muscles: six muscles extrinsic to the eyeball (the lateral, medial, superior and inferior recti, and the superior and inferior oblique); and two muscles intrinsic to the eyeball: the iris sphincter (whose contraction reduces the diameter of the pupil, thus the amount of light that reaches the retina) and the ciliary muscle (whose contraction increases the curvature of the lens, thus bringing closer the focus of the incoming light rays). Five of the six intrinsic muscles (excluding the lateral rectus), and all intrinsic muscles are motorized by efferents whose cell bodies reside in the caudal midbrain. The extrinsic muscles are controlled by bona fide motor neurons (that we call “direct motoneurons” (*1*)) distributed in two motor nuclei: oculomotor and trochlear; the intrinsic muscles are controlled by preganglionic neurons (or “visceral motoneurons”, that we call “indirect motoneurons” (*1*)), that form the nucleus of Edinger-Westphal, and contract the muscles via a relay in a ganglion: the ciliary ganglion located behind the eyeball.

In the general classification of efferents — which was established in the XIXth and early XXth century on gross anatomical and physiological criteria and has kept its normative status to this day; for a history see (*1–3*) — the trochlear and oculomotor nuclei are categorized as “somatic” (with the occasional qualification of being “special somatic”, shared by the hypoglossal and abducens, on account of the “highly specialized” nature of their target muscles) (*4*). The visceral (or indirect) pathway to the intrinsic muscles of the eye, comprising the preganglionic nucleus of Edinger-Westphal (EW) and the ciliary ganglion, is placed in the so-called “parasympathetic” division of the autonomic nervous system (*5*).

Here we revisit the ontogeny of all neurons of the midbrain motor pathway, motor (direct and indirect) and ganglionic (on the path of the indirect motoneurons), and find that their development and genetic signatures exclude to put them in series with any other motoneurons or autonomic ganglia in the body. In addition, the direct and indirect motoneurons are sufficiently similar that we could not find a differential marker in mouse. Thus, the midbrain motor pathways to the eye (direct, indirect and ganglionic), are neither “somatic” nor “parasympathetic” respectively, but collectively form a separate division of the vertebrate motor systems.

## Results

### Genetic characterization and dependencies of the murine midbrain efferent nuclei

In the mouse embryo, only two groups of efferent neurons are apparent at the mid-hindbrain boundary at embryonic day 13.5 (E13.5) by detection of the cholinergic transporter *VAChT* (**Fig. 1A,B**), and they all co-express the transcription factors *Isl1* and *Phox2b* : the trochlear nucleus (Mo4) caudally and the oculomotor nucleus (Mo3) rostrally. The EW is not characterized in mice and has been difficult to map in most species: since the first attempts to identify the central neurons for contracting the pupillary and ciliary muscles — (*6*) compile more than 100 studies from 1862 to 1986 — this “vast literature” (*7*) has been marred by a lack of congruence between cytoarchitectonic features and tracing or physiological experiments. In the late XXth century, this discordance culminated in the conflation of preganglionic neurons for the ciliary ganglion with a nearby group of interneurons, functionally unrelated, under the common term “nucleus of Edinger-Westphal” (recounted in (*8*)). In chicken, retrograde degeneration experiments have led to propose that the Edinger-Westphal neurons are in a well-delineated, previously described, “accessory oculomotor nucleus” (*9*, *10*), which was later spotted as positive for the transcription factor *Sim2* (*11*). A constant feature of the vertebrates is that the EW project in the oculomotor nerve (nIII), which, combined with the difficulty of delineating EW, has led to the concept of an oculomotor complex (OMC) encompassing Mo3 and EW.

**Figure 1.**
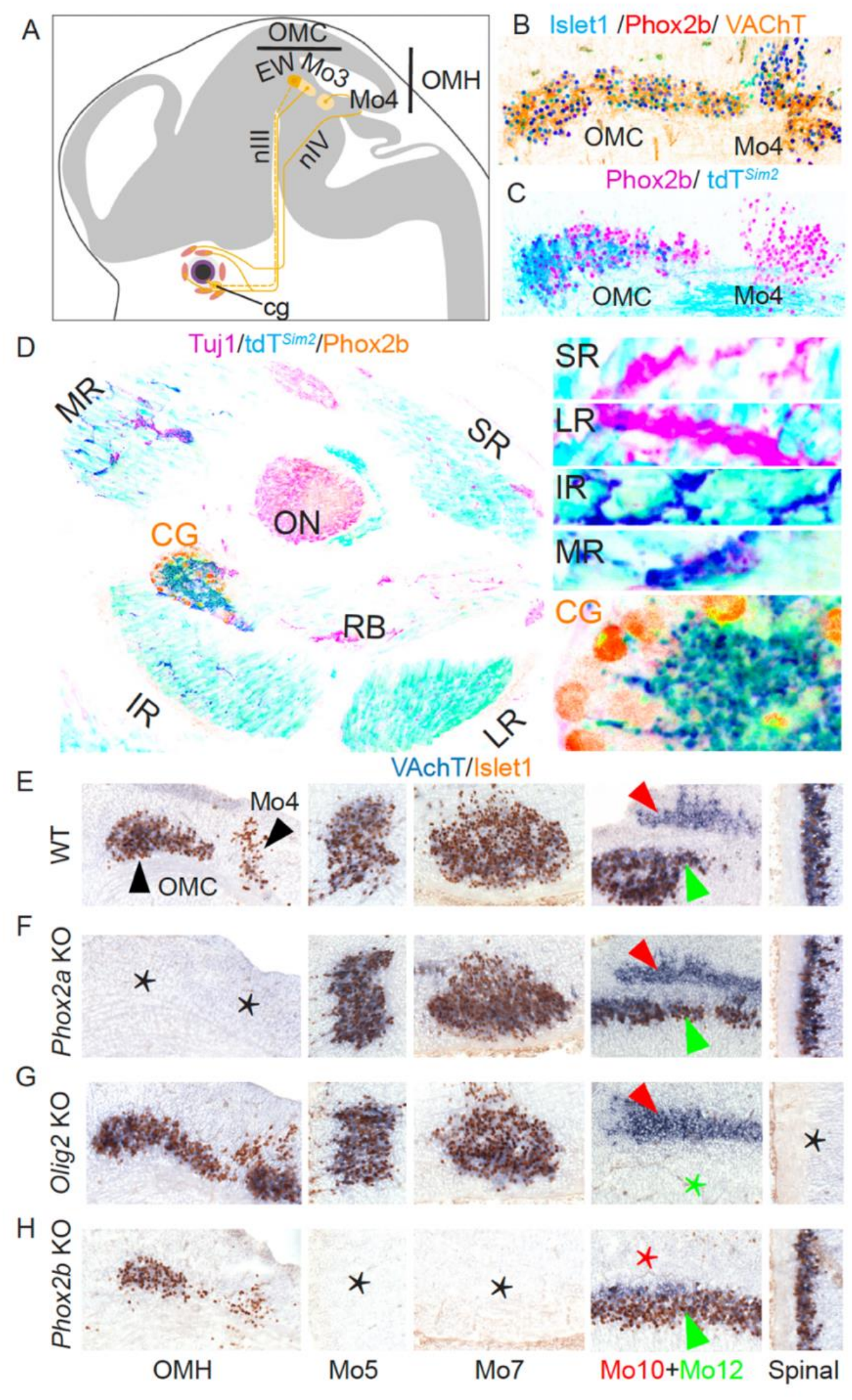
Identification of the murine Edinger-Westphal nucleus in the OMH and genetic dependencies of the OMH. (**A**) Schematic of the midbrain motor pathway in a E13.5 mouse embryo. (**B**) Parasagittal section through the OMH showing that all efferents, thus EW, co-express *VAChT*, *Islet1* and *Phox2b*. (**C**) Parasagittal section through the OMH showing co-expression of *Phox2b* and *Sim2::Cre* at the anterior pole of the OMC (**D**) Parasagittal section through the retro-ocular region of a *Sim2::Cre;Rosa^tdT^* E16.5 embryo showing the pattern of innervation of the ciliary ganglion (CG, orange) and the extraocular muscles (which have all recombined the *Rosa^tdT^* locus, thus are cyan): lateral, median, superior, and inferior recti (LR, MR, SR and IR) and retractor bulbi (RB). *Sim2* neurons project to CG, IR and MR (insets on the right, nerve fibers are Tuj1+/tdT+, thus magenta+cyan = dark blue), but not to SR (which travel in the superior branch of nIII) nor LR or RB (provided by nVI) (insets, nerve fibers are Tuj1+/tdT-, thus magenta). Note that the close ups for LR and SR were chosen in another plane of section than the general view, for a better view of nerve fibers. (**E**-**H**) Compared genetic dependencies of the midbrain, hindbrain and spinal efferents, assessed on parasagittal sections at E13.5 on the indicated genetic backgrounds and with the indicated probes. Hindbrain motoneurons are exemplified by Mo5 and Mo7 for branchiomotor neurons and Mo10 for preganglionics; spinal motoneurons are represented by the ventral motor column of the cervical spinal cord and Mo12, an outlier of the spinal series situated in the hindbrain (*1*). Note that Mo10 does not express *Islet1*, which was not reported previously to our knowledge, thus representing an exception to the summary in Table 2 of (*1*). cg: ciliary ganglion; EW: Edinger Westphal; Mo3: oculomotor nucleus; Mo4: trochlear nucleus; Mo5: trigeminal nucleus; Mo7 facial nucleus; Mo10: dorsal motor nucleus of the vagus nerve; Mo12: hypoglossal nucleus; nIII: oculomotor nerve; nIV: trochlear nerve; OMC: oculomotor complex; OMH oculomotor hub; an asterisk denotes a missing nucleus.

We verified that, like in chicken, a contingent of *Phox2b*+ cells in the anterior efferents expressed *Sim2* (**Fig. S1A**) and constructed a mouse line in which the *Cre* recombinase is controlled by *Sim2* regulatory sequences, reproducing the endogenous *Sim2* expression in the midbrain efferents (compare **Fig. 1C** with **Fig. S1A**) and elsewhere (**Fig. S2**). Projections of the *Sim2* midbrain efferents did target the ciliary ganglion, but together with a subset of extraocular muscles: the inferior and medial recti (and not the superior rectus) (**Fig. 1D**). Thus, in mouse, the projections of *Sim2* cells are destined to the whole inferior branch of the oculomotor nerve, and the EW thus corresponds to only a subset of the Sim2+ rostral pole of the OMC. There is so far no cytoarchitectonic or genetic criterion to delineate EW inside the OMC, thus to distinguish it from Mo3, and Mo3 from the OMC. This might represent a species difference with chicken, although the retrograde experiments based on ocular or ganglionic extirpations that established the accessory oculomotor nucleus as the EW in chicken (*9*, *10*) fall short of establishing its specificity for the ciliary ganglion.

Of note, the OMC abuts the caudal aspect of the large population of *Cart+* interneurons (**Fig. S1B**) that have come to share the “EW” label (see above, e.g. (*12*, *13*)). Thus, at least in mouse at E13.5, the OMC (including the preganglionic EW), and the “centrally projecting” EW (*8*) — better termed “pseudo-EW” (*1*) — are distinct anatomic entities, albeit adjacent on the rostro-caudal axis.

We have previously shown, and confirm below, that the knockout of the homeodomain transcription factor *Phox2a* (switched on in progenitors of Mo3 and Mo4 (*14*)) eliminates all midbrain efferents, together with their nerves of projection: the trochlear (nIV) for Mo4 and the oculomotor (nIII), shared by Mo3 and EW (*14*) (and **Fig. 1E,F**). This single experiment puts all midbrain efferents (Mo4, Mo3 and EW, that we collectively call the oculomotor hub (OMH) (*1*)) in the same class, and in a different one from all other efferents, none of which depend on *Phox2a*: branchial motoneurons and preganglionics of the hindbrain (which express *Phox2a* but do not depend on it) and somatic motoneurons and preganglionics of the spinal cord (which never express *Phox2a* in the first place) (**Fig. 1E,F** and (*15*) for spinal preganglionics). A second homeodomain transcriptional factor, *Lmx1b,* is uniquely required for the birth of the OMH: (*1*, *16*); Conversely, *Olig2*, the determinant of all spinal efferents (*1*) has no role in the OMH (**Fig. 1E,G**); and *Phox2b*, the determinant of hindbrain efferents (**Fig. 1E,H**) and (*17*)) has only discrete post-mitotic differentiation roles in the OMH: its inactivation causes a slight disorganization or decompaction of Mo3 and mostly Mo4 (**Fig. 1E,H** and **Fig. S3A,B**), as well as down-regulation of *Sim2* and *Pvalb* (**Fig. S3C,D**). Thus the roles of the two *Phox2* paralogs differ radically between midbrain and hindbrain efferents, in line with their inverted chronology of expression in progenitors versus post-mitotic precursors (*14*) and the inability of *Phox2b* to rescue the ablation of *Phox2a* in the OMH (*18*).

To further document the idiosyncrasies of the midbrain efferents, we compared them by single nucleus sequencing with other motor neuron groups (or *nuclei*, not to be confused with the *cell nuclei* that were sequenced): two exemplars of branchiomotor nuclei (*1*) — the trigeminal (Mo5) and spinal (Mo11) — and somatic motor neurons of the cervical spinal cord (**Fig. 2A**). On a UMAP, each motor nucleus segregated in a distinct cluster, except Mo5, which was split in 2 (**Fig. 2B**). We explored the genetic kinship among motor nuclei in an unbiased way, by looking for the 100 top differentially expressed genes that distinguish any set of the 4 motor nuclei (i.e. clusters, except for the two Mo5 clusters, considered as one nucleus) from its complementary set (**Fig. 2C**, **Fig. S4**). Among the 34/100 top genes that were higher in a set comprising the OMH (**Fig. 2C**), a vast majority (24/34) were specific for it (i.e. distinguished the OMH from all other motor nuclei) and 6 were restricted to OMH+branchiomotor (Mo5+Mo11) versus somatic neurons. None of the top 34 genes were specific to OMH+somatic motor neurons, which is notable given the long-standing tradition of classifying Mo3+Mo4 as “somatic” (see above). Among the 24 OMH-specific genes, 9 were transcription factors. Some are involved in the patterning of the mid-hindbrain boundary (*Otx1/2*, *Pax5*, *En2* (*19*)) and their presence in E13.5 OMH post-mitotic precursors might be residual from this earlier expression (which does not preclude a role in OMH dividing progenitors); others were strong and discreet markers of post-mitotic OMH precursors: *Sim2* and *Eya1/2* (**Fig. 2D** and (*20*)).

**Figure 2.**
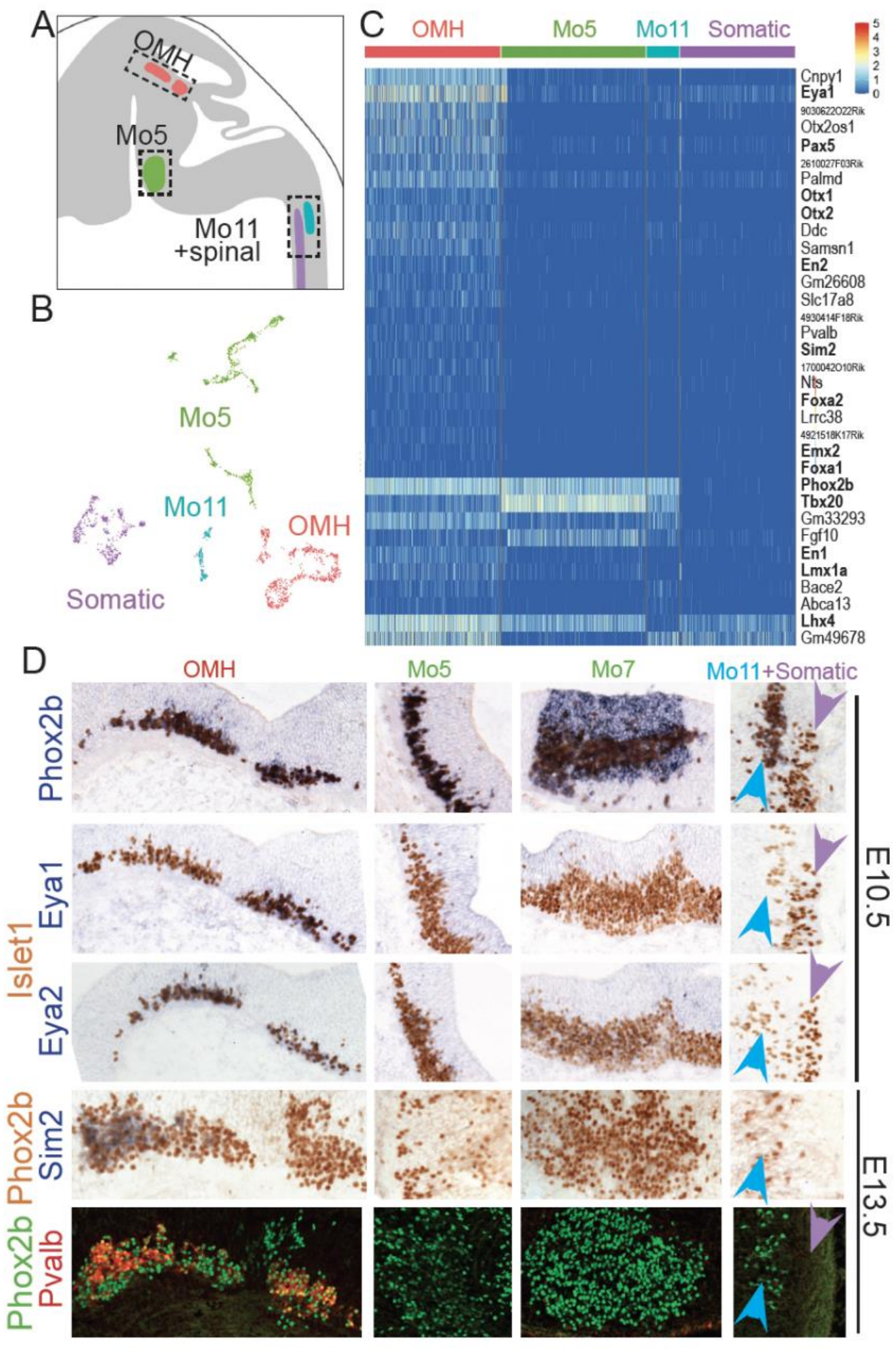
Transcriptomic analysis of midbrain, hindbrain and spinal motoneurons. (**A**) Schematic of the CNS of an E13.5 mouse embryo, showing the three regions (boxed areas) which were dissected for single-nucleus sequencing analysis. (**B**) Uniform Manifold Approximation and Projection (UMAP) of neuronal nuclei isolated from the four motor nuclei (OMH, Mo5, Mo11 and the spinal motor column dissected from E13.5 mice); Mo5 is split in two clusters. (**C**) Heatmap of highest scoring genes in an all-versus-all comparison of their dichotomized expression pattern among the four dissected motor nuclei (see ‘Materials and methods’), except genes absent from the OMH (shown in **Fig. S4**). Genes are ordered by expression pattern, rather than score. Note that *Lhx4*, known as a marker of both hindbrain and spinal motoneurons(*76*, *77*) is not expressed at this stage in Mo11, which is thus an exception in the summary of Table 2 in (*1*). (**D**) Detection of 5 high scoring genes on parasagittal sections at E10.5 or E13.5: *Phox2b* (shared between the OMH and branchiomotor neurons), *Eya1*, *Eya2, Sim2* and *Paravalbumin* (specific to the OMH).

Altogether, our genetic and transcriptomic data show that the direct and indirect motor neurons of the midbrain are genetically unrelated to those of the hindbrain and spinal cord, and conversely, are highly related to each other.

### Ontogeny of the ciliary ganglion

The study of the development of the ciliary ganglion is more than a century old (*21*) predating even the discovery of the neural crest, from which the ganglion is derived — as demonstrated in chicken by (*22*). Based on descriptive evidence, cranial nerves (specifically the oculomotor and/or the ophthalmic branch of the trigeminal) were repeatedly proposed as guides for the migration of the ganglion precursors (*23–27*). Such a mechanism was eventually demonstrated for other autonomic ganglia of the head, heart and esophagus, whose proximal origin is in the Schwann cell-precursors of their afferent nerve (*23*, *28–30*) — unlike sympathetic ganglia which form mostly from freely migrating neural crest, before arrival of the preganglionic nerve fibers (*31*). One dissenting study, largely forgotten, argued for a nerve-independent origin of the ciliary ganglion based on surgical ablation of the chicken midbrain before the outgrowth of the oculomotor nerve (*32*). We reexamined this issue in mouse and chicken.

First, we documented the time course of appearance of ciliary ganglion precursors (**Fig. 3A**): in mouse, as early as E9.5, when Mo3 neurons have barely started to project outside the CNS, a loose cluster of *Sox10*+ cells was apparent behind the forming optic vesicle, some of which co-expressed *Phox2b* and others not (**inset**), suggesting that they collectively constitute one population — a fraction of which at least is transitioning from a *Sox10^+^/Phox2b^—^* to a *Sox10^+^/Phox2b^+^* state — that we thereafter call *Sox10/Phox2b* retro-ocular cells. At E10 the growing fibers of nIII had invaded the periocular mesenchyme, but not yet reached the *Sox10*/*Phox2b* cells, now more numerous. The first encounter between nerve and ciliary ganglion precursors occurred at E10.5, and only at E11.5 was the anlagen of the ciliary ganglion largely overtaken by fibers from nIII and the ophthalmic branch of nV. Thus, in contrast with other autonomic ganglia of the head (*23*, *29*), the precursors of the ciliary ganglia appear close to their final location before the arrival of the afferent nerve: this chronology, by itself, rules out an instructive role for the latter. A similar dynamic was observed in chicken (**Fig. S5**) despite the much larger size of the ciliary ganglion: the first *Sox10/Phox2b* retro-ocular cells appeared ahead of the growing oculomotor nerve at E2+22h, in the vicinity of the internal carotid artery, and their rapidly expanding population was overtaken by the nerve at E3+2h.

**Figure 3.**
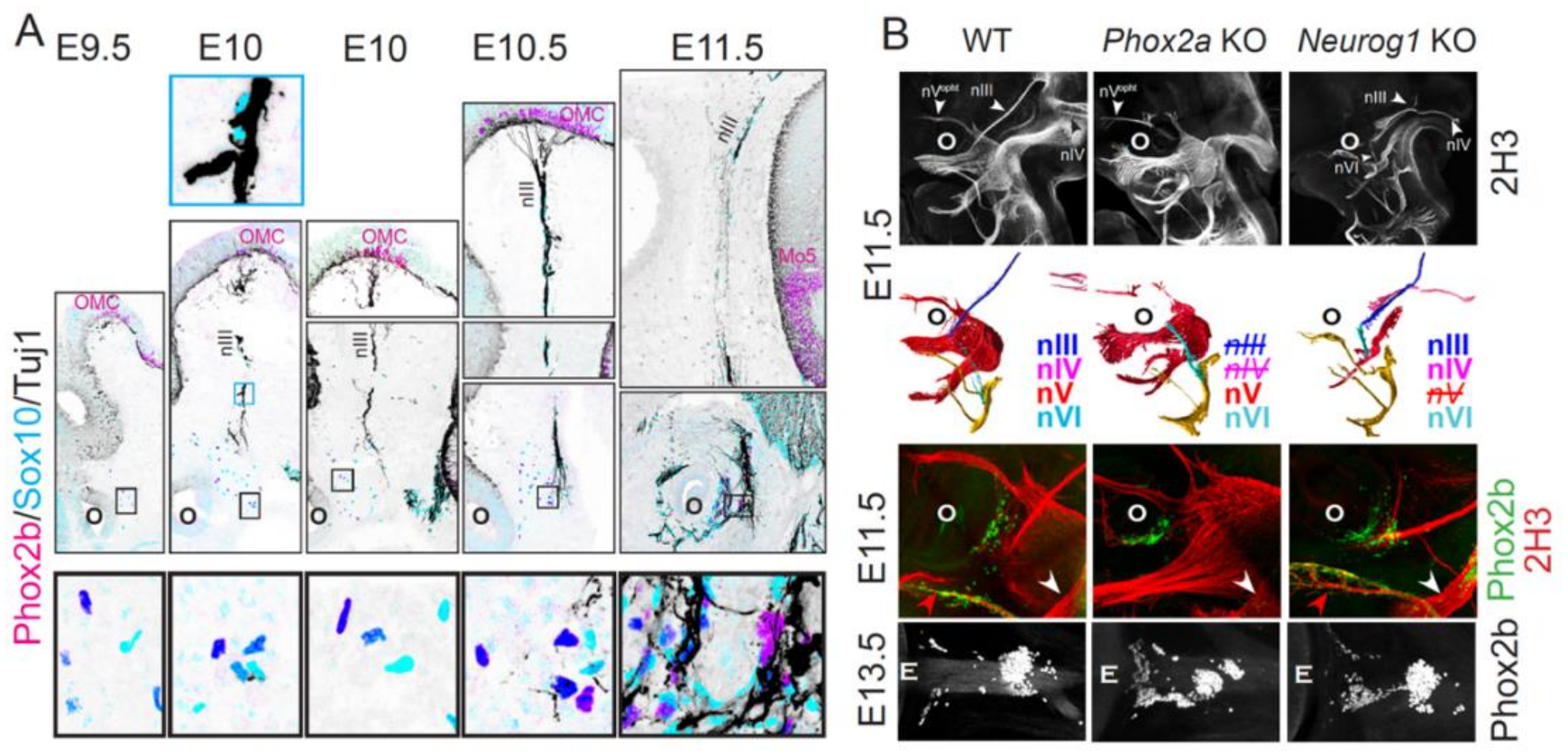
The ciliary ganglion forms independently of the oculomotor and trigeminal nerves. (**A**) Parasagittal sections through mouse embryos at the indicated developmental stages stained for the indicated markers. From E9 to E10 an increasing number of *Sox10* (cyan) and *Phox2b/Sox10* cells (purple) are seen (insets below) caudally to the optic vesicle (O) before the oculomotor nerve (nIII) has reached this region. From E10 to E11.5, fibers from nIII overtake these cells, some which are losing *Sox10* expression and express mainly *Phox2b* (magenta). Schwann cell precursors along the nerve express only *Sox10* (upper inset at E10) as opposed to *Sox10* + *Phox2b* on other cranial nerves (*29*). (**B**) (**top**) Views of E11.5 wholemount mouse embryos of the indicated genotype stained for neurofilaments (2H3) and three-dimensional reconstruction of the cranial nerves showing cranial nerves III (oculomotor), IV (trochlear), V (trigeminal), V^opht^ (ophthalmic branch of the trigeminal nerve), VI (abducens), VII (facial); In the reconstruction, the ablated nerves are indicated by a crossed-out number. (**bottom**) Immunofluorescence for *Phox2b* (green) and *2H3* (red) on E11.5 wholemount mouse embryos, or for *Phox2b* alone on thick horizontal sections of E13.5 embryos of the indicated genotypes, showing the ciliary ganglion, forming despite nerve ablation. O: optic vesicle; white arrowhead: motor branch of the trigeminal nerve (mandibular nerve); red arrowhead: greater superficial petrosal nerve (branch of nerve VII (facial)). E, eye.

We experimentally confirmed the nerve-independence of ciliary ganglion formation in mice: in *Phox2a* KO embryos, which lack all midbrain efferents (see above), thus OMC and nIII (together with Mo4 and nIV), the ciliary ganglion nevertheless forms, indistinguishable from wild type at E11.5 and E13.5 (**Fig. 3B**). The ciliary ganglion also forms in *Neurog1* KO embryos which lack the trigeminal ganglion, thus the ophthalmic branch of the trigeminal nerve (nV) (**Fig. 3B**). To rule out a redundant role of the two nerves, we removed both nIII and nV in a double *Neurog1/Phox2a* KO (**Fig. S6**): at E11.5, the loose ganglion anlage was comparable to the wild-type in the now nerve-free retro-ocular mesenchyme (**Fig. S6 left**), and at E13.5 it was still present, albeit partially displaced towards the eye ball, in a way that was difficult to quantify due to the variability of the ganglion in the wild type (**Fig. S6 middle & right**). Thus, fibers from nIII or nV play no role in the emergence of the ganglion but might have a redundant one later, in maintaining its size and position (perhaps unsurprisingly given their intimate anatomical relation with the ganglion). Finally we also eliminated 2 other nerves that project in the vicinity of the ciliary ganglion: the greater superficial petrosal nerve (a branch of the facial nerve that innervates the sphenopalatine ganglion), which does not form in *Neurog2* KO (*33*), and the abducens nerve, which innervates the lateral rectus and retractor bulbi and does not form in *Olig2* KO ((*1*) and refs therein): ablation of either of these nerves left the ciliary ganglion intact (**Fig. S7**). Short of lineage tracing, we cannot exclude that a modicum of Schwann Cell Precursors of the oculomotor nerve switch on *Phox2b* and contribute to the ganglion, as was shown for sympathetic ganglia (*34*). In chicken, such a dual origin could contribute to the large size of the ganglion, or preferentially to one of the two neuronal types described (*35*).

The nerve-independent formation of the ciliary ganglion raises the question of its proximal origin. We first verified that, like in chicken (*22*), the mouse ciliary ganglion is a neural crest derivative, using a *Wnt1::Cre* or a *Htpa::Cre* line (**Fig. 4A**). Apart from the Schwann-cell precursors that cover the ocular, trochlear and ophthalmic branch of the trigeminal nerves — which we ruled out as the main source of the ciliary ganglion early anlage, see above — the neural crest makes two contributions to the periocular region: the periocular “ectomesenchyme” and the pericytes of all head arteries (*36*). An origin from the ectomesenchyme could entail that the precursors of ganglionic cells express *Foxc2* (*37*, *38*). Among the earliest retroocular *Sox10*/*Phox2b* cells at E9.5 we did detect *Foxc2/Sox10* cells just behind the optic vesicle (**Fig. 4B**, **left panels**). However, no cell co-expressed *Foxc2* and *Phox2b* cells (**Fig. 4B**, **right panels**), possibly because of the extinction of *Foxc2* when *Phox2b* is switched on. Whatever the case, we could not directly trace the origin of *Phox2b* ciliary ganglion precursors in mesectodermal *Foxc2* progenitors because the only *Foxc2^CreERT2^* line available, to our knowledge, does not recapitulate expression of the gene in the mesectoderm (**Fig. S8**).

**Figure 4.**
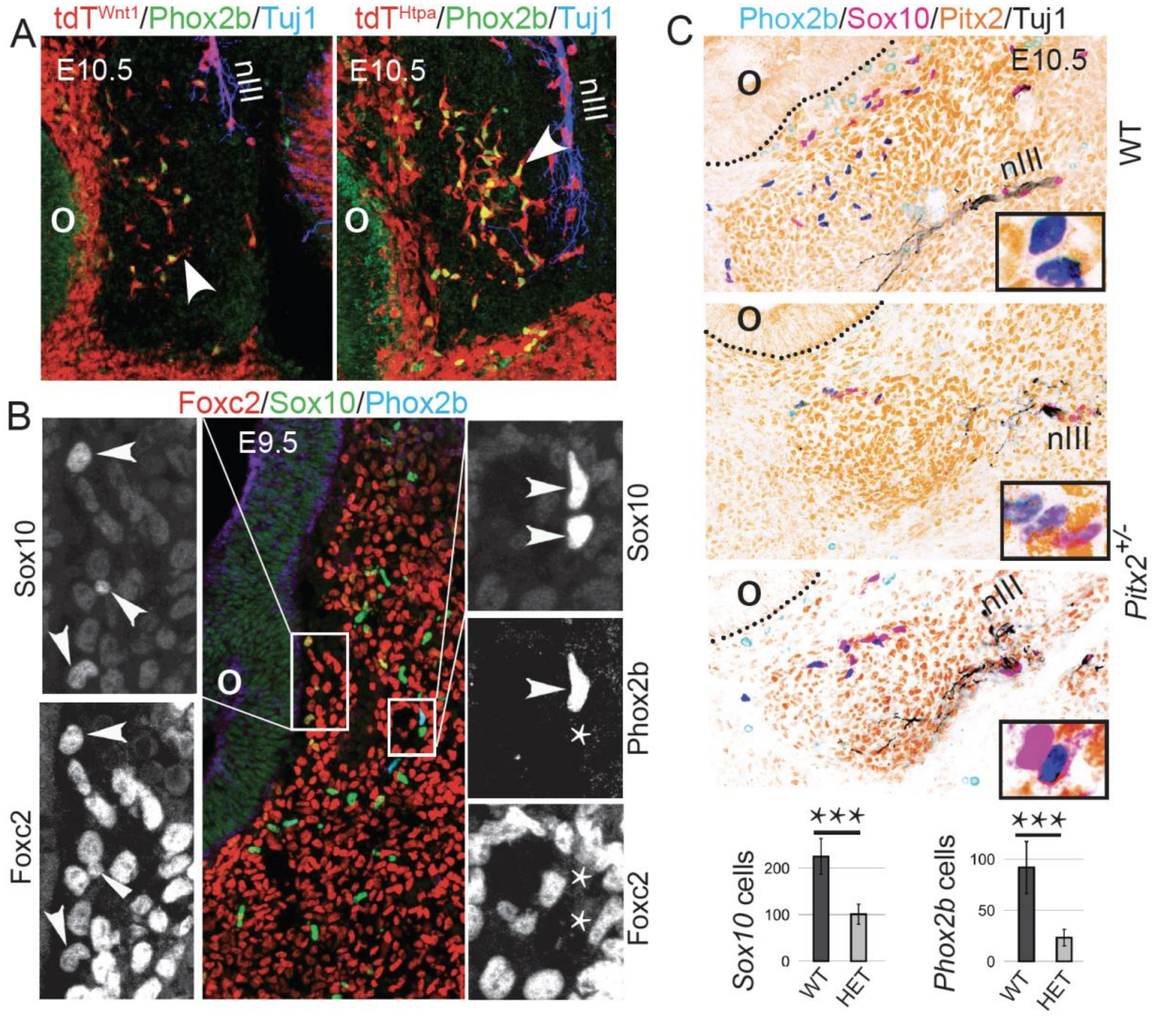
Emergence of the ciliary ganglion from the periocular mesenchyme. (**A**) **Derivation of the ciliary ganglion from the neural crest.** Combined immunofluorescence for *tdTomato* (red), *Phox2b* (green) and *tubulin 3* (blue) on sagittal sections of E10.5 *HtPA::Cre;RosatdT* (left) and *Wnt1::Cre;RosatdT* (right) mouse embryos. The white arrowheads indicate double labeling for *Phox2b* and *tdTomato* of ciliary ganglion precursors; nIII: cranial nerve III (oculomotor). (**B**) **The periocular ectomesenchyme contains *Sox10*/*Foxc2* co-expressing cells**. Parasagittal sections through the optic vesicle at E9.5 labeled with the indicated antibodies. The single channel panels show (left) double *Sox10/Foxc2* cells close to the eye, and (right) *Sox10* or *Sox10/Phox2b* cells lacking *Foxc2* expression, further from the eye, the former representing putative precursors of the latter, but see text. (**C**) **Formation of the ciliary ganglion requires integrity of the extrinsic muscular anlage**. Parasagittal sections through the retroocular mesenchyme of E10.5 embryos, either WT or conditional mutants for *Pitx2* (see text), and count of *Sox10* and *Phox2b* cells in that region. Note that this method does not distinguish between mesenchymal cells and fiber associated SCPs (their respective status being sometimes difficult to assign), and thus underestimates the decrease in *Sox10* cells by including nIII-associated SCPs, presumably not affected. O: optic vesicle. ***: p<0.001

A major anatomic relation of the ciliary ganglion is the mass of extraocular muscles in which it is nested. Already at E10.5, the ganglionic precursors, still dispersed, were entirely embedded in the mesodermal anlage of the extraocular muscles (**Fig. 4C, Fig. S9**), representing the only neural crest-derived cells in that region (**Fig. 4A**). This pattern suggested a role for the extraocular muscular anlage in patterning the ganglion anlage. We verified this conjecture in a *Pitx2* KO background where the muscular anlage undergoes apoptosis (*39*). For the reason that the neural crest-derived periocular mesenchyme also expresses *Pitx2*, albeit at lower levels (*37*) and **Fig. S9**), we restricted the *Pitx2* genetic lesion to the mesodermal cells by combining a conditional *Pitx2^lox/lox^* allele (*40*) with a *Mesp1::Cre* allele (*41*). In E10.5 heterozygous mutants (which still have a muscular anlage albeit in the process of undergoing apoptosis (*39*)) the number of retroocular *Phox2b/Sox10* cells was dramatically reduced, and the residual cells were located for the most part at the periphery of the muscular anlage (**Fig. 4C**). This phenotype could reflect any of the following role for the muscular anlage: induction of differentiation of *Phox2b* cells, promotion of their proliferation or survival, or their chemotropic attraction. Thus, the extrinsic muscles of the eye organize the neuronal hub for the control of its intrinsic muscles (and both will end up innervated by nIII).

### Genetic signature of the ciliary ganglion

Does the uncommon mode of formation of the ciliary ganglion give rise to unique cell identities or does it converge on a genetic signature shared with other cranial autonomic ganglia? We explored this issue by ways of transcriptomics: we prepared single nuclei from both, the ciliary ganglion and the nearby sphenopalatine ganglion (a lacrimo-salivary ganglion chosen as a representative of the so-called “parasympathetic” division of the autonomic nervous system, derived from SCPs) at developmental stage E16.5, and compared them. On a Louvain clustering of their neural subset (see Material and Methods) (**Fig. 5A**) the ciliary ganglionic cells segregated from the sphenopalatine, in line with considerable differences in gene expression (**Fig. 5B,C,D**). Among the 47 top gene differentially expressed between the two ganglia (see Material and Methods) 5 were transcription factors: *Tbx20* and *Islet1* — expressed in the ciliary and sympathetic (*42*) but not in other ganglia of the head (**Fig. 5B,C**); *Hand2* — absent from the ciliary (as previously spotted by (*43*)) (**Fig. 5B,D**) but involved in the differentiation of all other autonomic ganglia: enteric (*44*, *45*), sympathetic (*46*, *47*) and lacrimo-salivary (or “parasympathetic”) (*48*) ; and *Rorb* (**Fig. 5B,C**) — specific to the ciliary ganglion among all autonomic ganglia (except for a weak and mosaic expression in the superior cervical ganglion). Two long non-coding RNA at the *Hand2* locus are also highly expressed in lacrimo-salivary but not ciliary ganglia (**Fig. 5B**). Finally, the ciliary ganglion expresses the pan-autonomic determinant *Phox2b* like all other autonomic ganglia, but displays a unique haploinsufficient phenotype for it (*49*) and (**Fig. S10**).

**Figure 5.**
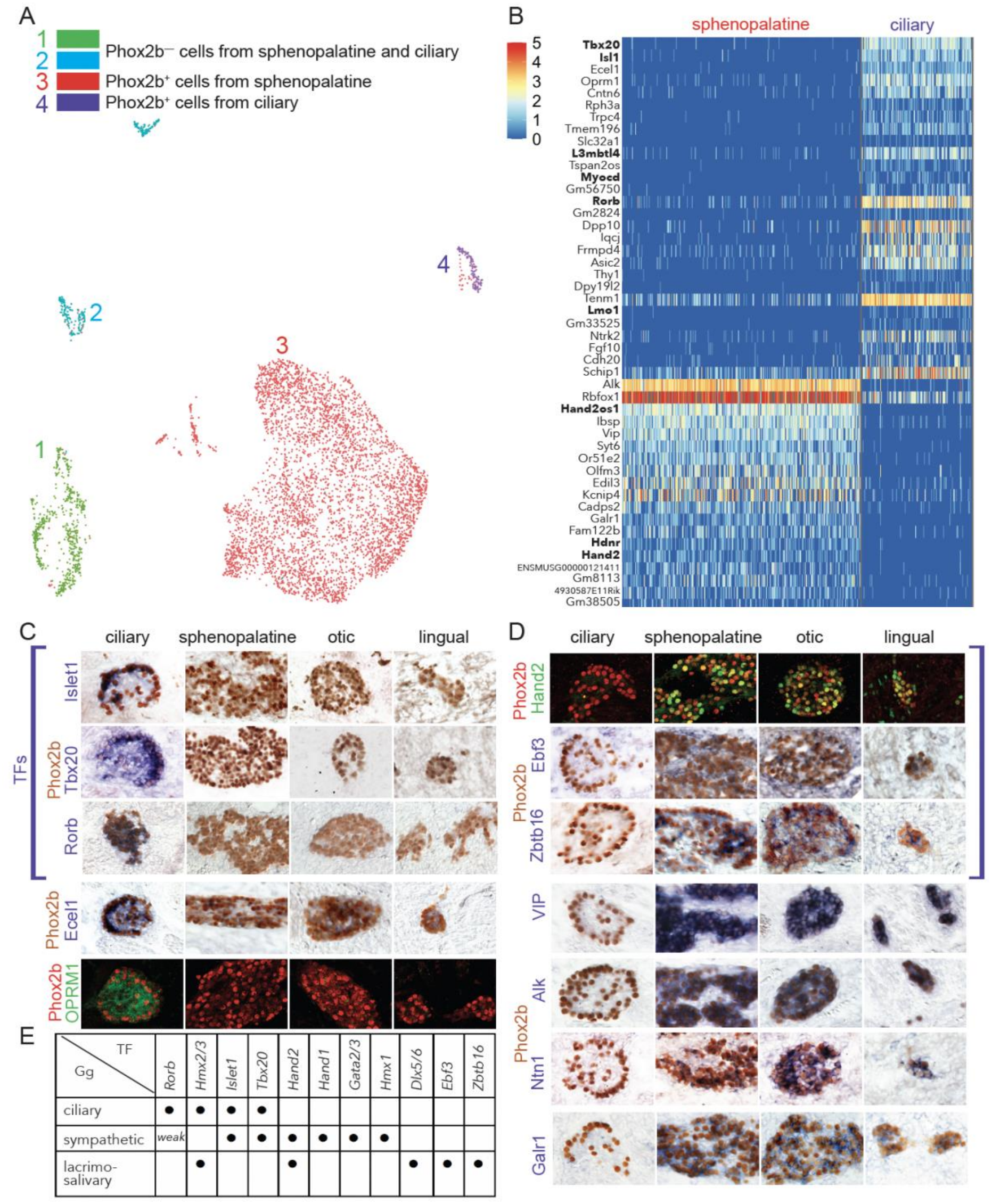
Transcriptomic analysis of the ciliary ganglion. (**A**) UMAP of all nuclei from neurons (selected as per the Material and Methods), parsed in 4 clusters, color coded. Note that some cells derived from the sphenopalatine ganglion dissection (red) spatially group together with the ciliary ganglion (purple), so that the Louvain clustering (as cluster 3) reflects more closely the anatomical origin than the 2D pattern of the UMAP. (**B**) Heatmap of the top genes differentially expressed between ciliary and sphenopalatine (see Material and Methods). Transcription factors (and two long noncoding RNAs linked to *dHand*, *Hand2os1* and *Hdr*) are in bold. (**C**,**D**) Parasagittal sections of the head at E16.5 (except for *Rorb* shown at E13.5 because it largely down regulated at E16.5), through the ciliary and 3 other head ganglia (the “lacrimo-salivary” ganglia (*2*): otic, sphenopalatine and lingual) with dual detection (by double immunofluorescence or combined immunohistochemistry and in situ hybridization) of *Phox2b* and indicated markers, either expressed in the ciliary alone (or much stronger in the ciliary, in the case of *Ecel1*) (**C**), or excluded from the ciliary alone (**D**). Three of the tested genes (*Ebf3, Ntn1,* and *Zbtb16*) were found in a previous transcriptomic study (*42*). Transcription factors (TF) are bracketed. (**E**) Transcription factor codes of the ciliary, lacrimo-salivary and sympathetic ganglia based on this and previous studies.

Thus, as a straightforward consequence of its original mode of development, the ganglion displays an original genetic signature — including transcriptional factors likely to sit upstream of many other identity traits — which places it in a class by itself (**Fig. 5E**).

## Discussion

A long-standing tradition, formalized by Herrick (*4*) has placed the oculomotor and trochlear nuclei in series with the somatic motor neurons of the spinal cord. We have offered a critique of this classification on its own anatomical terms in (*1*). Here, we synthesize and further substantiate the genetic data that show Mo3 and Mo4 to be unrelated to spinal cord motoneurons, including their hindbrain outliers, the abducens (Mo6) and hypoglossal (Mo12) nuclei — which Herrick had grouped with Mo3 and Mo4 in a “special somatic” subcategory, to reflect the “specialized” roles of the eye and tongue muscles; however this subcategory has no basis in genetics: Mo3 and Mo4 are in a class by themselves. This situation reveals the evolutionary oddity that, collectively, the extrinsic muscles of the eye are innervated by two classes of motoneurons: 5 of them by midbrain efferents, and the lateral rectus (and retractor bulbi in species which have one) by the spinal-like (somatic) Mo6. Given that all neurons to extraocular muscles are relatively spared in spinal lateral amyotrophy irrespective of their class, this situation calls into doubt a neuron-type specific and cell-intrinsic mechanism for the disease, as per a major line of research [e.g.(*50*)].

The indirect (or “visceral”) contingent of the midbrain efferents have, for a while, kept an ambiguous position in the autonomic nervous system. Langley originally placed the “tectal” pathway among a system of nerves “related” to the sympathetic (grouped together with other cranial ones, and alongside the sacral and the enteric) (*51*). A decade later, Gaskell placed the tectal pathway in a tripartite configuration of the autonomic outflow, separate from the “bulbo-sacral” and from the “thoracico-lumbar” (they occupy, respectively, chapters IV, III, and II of *The Involuntary nervous system* (*52*)). Soon after, Langley integrated the tectal pathway in his “parasympathetic” division, while preserving a hint of its separate status: within the parasympathetic, he isolated the “ocular” (or “tectal”) outflow from the “oroanal” (or “bulbo-sacral”) (see cladogram of Fig. 1 in (*5*)), in a way that he did not justify, and despite the tectal being anatomically much closer to the bulbar than the sacral. His reticence to integrate seamlessly the midbrain pathway in a body-wide system of nerves must have stemmed from its special function: to adapt the eye to what it sees, ostensibly without relation to the “interior milieu” that the autonomic system classically attends to. This nuance of classification, allowed by the term “bulbo-sacral”, was later erased, and the “tectal” was engulfed in the “cranio-sacral” (e.g.(*53*)). An argument in favor of the “parasympathetic” affiliation might have been, in Langley’s and, mostly, his successors’ minds, the antagonism that electrical excitation of the sympathetic and oculomotor nerves, or application of noradrenergic and cholinergic agonists, display on the size of the pupil. However, there never was solid evidence, nor credible anatomic basis, for the involvement of the sympathetic pathway in any of the visual reflexes, all of which are abolished by severance of the sole oculomotor nerve (*54*): for all we know, the only visual function of the sympathetic input to the iris dilator, is to widen the range of the pupil’s size by endowing the iris with a more dilated default state and a tonic resistance to the phasic action of the midbrain pathway, whose entrainment of the sphincter ensures alone the response of the pupil to light. Thus, “there is not real antagonism of sympathetic and [midbrain] influences acting on the pupil” (*55*), or, more cautiously formulated: such antagonism is starkly imbalanced. As to the accommodation reflex (to distance), it is insured by the ciliary muscle, which receives no sympathetic innervation to begin with.

Alongside the special function of the midbrain autonomic pathway, morphological peculiarities were noted early on, such as the rare calyx type of synapses that ganglionic cells receive from EW in chicken (*56*), or the myelination of the postganglionic fibers, unusual in the autonomic nervous system (*57*, *58*), both features suited to the high speed of visual reflexes. Our study uncovers many more and deeper idiosyncrasies in the development and genetic make-up of its constituent cells, preganglionic and ganglionic, whereby the midbrain autonomic pathway appears as an evolutionary novelty, rather than a serial homologue of anything else in the autonomic outflow, including the so-called “parasympathetic” class (which we advocate to dismantle on many other grounds, in favor of a more pluralistic and realistic view of the autonomic nervous system (*2*)). On the other hand, the preganglionics are highly related to the nearby classical motoneurons or “direct efferents” (for the extrinsic muscles of the eye). Together, they form an “oculomotor hub”, genetically unified (by their central neurons) and physiologically integrated, devoted to tuning the eye to its environment. The physiological integration is well exemplified by the “near triad”, which combines convergence of the eye balls, narrowing of the pupil and lens accommodation (*59*).

Of note, the combined genetic similarity and physiological integration of direct and indirect (or visceral/autonomic) efferents, so evident in the midbrain, is also noticeable at two other levels of the neuraxis: the hindbrain and spinal cord [discussed in (*1*), and (**Fig. S11**)], suggesting that a classification of the vertebrate efferents in 3 classes arrayed along the rostro-caudal axis of the vertebrate central nervous system, each subdivided into direct and indirect subclasses — a description orthogonal to the “autonomic” category —, would be true to both genetics and physiology.

## Materials and Methods

### Animal models

#### Transgenic mouse lines

Breeding of mice, obtainment of mouse embryos and of cells from mouse embryos were performed in strict accordance with the recommendations of the French Ministry of Agriculture and have been approved by the Direction Départementale des Services Vétérinaires de Paris. The production of the *Sim2::Cre* mice were conducted with the approval from the French Ministry of Research, in accordance with the French Animal Care and Use Committee of Paris Descartes University (APAFIS#3985).

Mouse embryos were collected at the appropriate stage, at 9 AM on the day of the vaginal plug, considered as E0.5. The following strains were used: ***Brn4::Cre*** (*60*), ***Erbb3flox*** (*61*), ***Foxc2::CreERT2*** (*62*) (JAX stock #030182), ***HtPA::Cre*** (*63*) ***Mesp1::Cre*** (*41*), ***Neurog1GFP*** (*64*) (JAX stock #017306), ***Neurog2::CreERT2*** (*65*), ***Olig2::Cre*** (*66*) (JAX stock #025567), ***Phox2aTau-LacZ*** (*67*), ***Phox2b::Cre*** (*68*), ***Phox2bflox*** (*33*), ***Phox2bLacZ*** (*69*), ***Pitx2flox*** (*40*), *Rosalox-stop-lox-tdTomato* (***RosatdT***) (*70*), *Wnt1::Cre2* (***Wnt1::Cre***) (JAX stock #022137)(*71*).

The *Sim2::Cre* mouse was generated through CRISPR-READI technology as previously described by (*72*). The targeting construct consisted of 400 bp of homology upstream and downstream of the targeting site (before the stop codon) and included a P2A sequence followed by Cre recombinase (**Fig. S2C**). The elements were synthesized by Twist Biosciences and Gibson cloned into a pAAV2 vector. A serotype 6 recombinant AAV vector harboring the targeting construct was produced by the rAAV platform at Imagine Institute. The targeting guide sequence used was CAACGGCAGGTGACCCGCCA.

C57Bl/6J female mice (4 weeks old from Janvier Labs) were superovulated by intraperitoneal injection of 5 IU PMSG (SYNCRO-PART® PMSG 600 UI, Ceva) followed by 5 IU hCG (Chorulon 1500 UI, Intervet) at an interval of 46h-48h and mated with C57BL/6J male mice. The next day, zygotes were collected from the oviducts and exposed to hyaluronidase (H3884, Sigma-Aldrich) to remove the cumulus cells and then placed in M2 medium (M7167, Sigma-Aldrich) into a CO2 incubator (5% CO2, 37°C).

The single guide RNA (IDT) was hybridized with wild-type cas9 protein (IDT) (respectively 100 ng/uL and 1,5 uM) The total volume was adjusted to 50 uL with Opti-MEM (Life Technologies). A glass chamber with 1 mm gap platinum plate electrodes (CUY5001P1–1.5, NEPA GENE Co. Ltd) was filled with 5-7 μL of RNPs containing medium. Batches of 50 zygotes were aligned in the chamber and repeated pulses were applied (4 poring pulses 40 V, 3.5 ms, interval 50 ms, 10% voltage decay, polarity+) followed by 5 “transfer pulses” (5 V, 50 ms, interval 50 ms, 40% voltage decay; alternating + and − polarity).

Surviving zygotes were placed in KSOM medium (MR-106-D, Merck-Millipore) containing the AAV vector (10^8 VG/mL) and cultured overnight to two-cell stage.

Two-cell embryos were washed and then transferred into the oviduct of B6CBAF1 pseudo-pregnant females. The generated *Sim2::Cre* founders were validated by PCR genotyping and Sanger sequencing. The F1 generation offspring were further confirmed by PCR and sequencing, and back-crossed on C57Bl/6J background.

#### Chicken

JA57 chicken fertilized eggs were provided by EARL Morizeau (8 rue du Moulin, 28190 Dangers, France). They were incubated at 38°C in a Sanyo MIR-253 incubator for the appropriate length of time.

### Tissue preparation for histological analysis

#### Mouse embryos

Embryos were freshly dissected, washed with 1X phosphate-buffered saline solution (PBS, Eurobio Scientific) and fixed overnight in 4% paraformaldehyde (PFA, Sigma-Aldrich) at 4°C. Tissues were washed three times in 1X PBS and treated in 15% sucrose (Sigma-Aldrich) to cryopreserve the tissues for frozen sections. Tissues were embedded in optimal cutting temperature (OCT) compound and snap frozen. Tissues were cut at 14 μm (for in situ hybridization and immunochemistry) or 25-30 μm (for immunofluorescence) with cryostat (Leica CM 3050 S). Frozen tissues and tissue sections were stored at -80°C until staining.

#### Chicken embryos

Chicken embryos were freshly dissected, directly fixed for 1h in PFA 4% at 4°C and washed three times in PBS 1X. They were embedded in sucrose 15% for 1h for cryopreservation and directly snap-frozen in gelatine/sucrose. Tissues were cut at 25-30 μm. Frozen tissues and tissue sections were stored at -80°C until staining.

### Histological analysis

***In situ hybridization and immunochemistry*** were performed as described in (***42***). Images were taken on a Leica bright-field microscope with a 10X, 20X dry or 40X oil immersion objective and treated on the Fiji software or by Adobe Photoshop.

#### Immunofluorescence for thin cryosections

Slides with frozen tissue sections were washed in jars in PBS 1X for 1h at room temperature (RT) on a microplate shaker. Then, they were incubated overnight at 4°C with primary antibodies diluted in a permeabilization solution (0.5% Triton X-100 (Sigma-Aldrich) ; 20% Fetal Calf Serum (FCS, VWR)) in 1X PBS. The following day, samples were washed three times (10 min each) with 1X PBS at RT. Secondary antibody incubation was conducted in 1X PBS in the dark for 2h at RT. Lastly, samples were washed in 1X PBS at RT and mounted with Fluoromount (Invitrogen). Images were taken on an inverted LSM 880 Airyscan Zeiss microscope with 10X and 20X objectives. Resulting images were analysed on the Fiji software and edited on Adobe Photoshop.

#### Immunofluorescence for 300 μm cryosections

Transverse sections of E13.5 embryos were made at the level of the eye on a cryostat (Leica CM 3050 S) at 300 μm, then collected with a brush and placed on a 24-well plate (Sarstedt) in 1X PBS. The floating sections were washed three times (10 min each) in 1X PBS at RT on a microplate shaker. All following steps are performed on a microplate shaker. Blocking was conducted for 1h at RT with a solution consisting of 20% FCS, 0.1%Triton X-100 and 0.1% Dimethyl Sulfoxide (DMSO, Sigma Aldrich) in 1X PBS. Primary antibody incubation was conducted in the same blocking solution at 4°C overnight. The following day, samples were washed three times (1h each) with blocking solution at RT. Secondary antibody incubation was conducted in the blocking solution in the dark at 4°C overnight. The following day, samples were washed three times (20 min each) in 1X PBS in the dark at RT. Samples were cleared first in 50% glycerol (Eurobio) in 1X PBS for around 6h, then transferred to 80% glycerol in 1X PBS and left overnight (or until samples have sunk) in the dark at 4°C. One sample per slide was mounted as follows: three bands of adhesive tape were added on top of the slide and an adequate size well was carved using a razor blade. The carved well was filled with 80% glycerol diluted in 1X PBS and the 300 μm section was placed on top. A coverslip was used to secure the section inside the well, using adhesive tape on the sides.

Images were taken on an inverted confocal microscope Leica Sp8. The objectives used were a HC PL APO CS2 20X NA0.75 and a HC PL APO CS2 40X NA1.25. Resulting images were analyzed on the Fiji software and edited on Adobe Photoshop.

<u>Note:</u> The tissue was not fully transparent by the end of this protocol, but sufficiently for imaging of shallow structures. If structure lied closer to the other side of the section, flipping and remounting was performed.

#### 3DISCO for E11.5 embryos, adapted from (73)

Whole E11.5 embryos were dissected, transferred to 2 mL Eppendorf tubes and fixed in 4% PFA in 1X PBS at 4°C on a tube rocker overnight (or approx. 16h). The following day, the samples were washed in 1X PBS, three times (at least 20 min each). All of the following steps of the protocol were done at RT on a tube rocker unless specified otherwise. Samples were dehydrated in a series of increasing methanol (VWR) concentrations (washes of 45 min in methanol 25%, 50%, 75%, 100%, in 1X PBS). An additional wash for 1h in methanol 100% was done to remove residual PBS. Once dehydrated, samples were bleached overnight at 4°C in methanol containing 6% H_2_O_2_ (Sigma), protected from light (by wrapping tubes in aluminum foil). Rehydration was done in a series of decreasing methanol concentrations (washes of 45 min in methanol 100%, 75%, 50%, 25% in 1X PBS). An additional wash of 1h in 1X PBS was done to remove residual methanol. Permeabilization and blocking was performed at RT overnight in the blocking solution PBSGT consisting of 0.2% gelatin (VWR), 0.5% Triton X100 and 0.01% Thimerosal in 1X PBS. Gelatin and water were combined first, then filtered before adding the rest. The same blocking solution was used to prepare antibody solutions. Primary antibodies were incubated for 4 days at 37°C on a tube rocker, then washed in the blocking solution six times (30 min each) at RT on a tube rocker, and incubated in secondary antibodies for 2 days at 37°C on a tube rocker, protected from light. The secondary antibody solution was filtered in 0.22 μm filter. The following steps were all performed in the dark (when possible). After immunostaining, the samples were washed in PBSGT 3 times (30 min each). Samples were then mounted in 2.5% agarose diluted in TAE buffer (Eurobio Scientific). Samples were dehydrated in a series of increasing concentration of methanol (washes of 45 min in methanol 20%, 40%, 60%, 80%, 100%, in water). An additional wash of 1h in methanol was done. Then, lipids were removed by washing in 2/3 Dichloromethane (DCM, Sigma-Aldrich) 1/3 methanol for 3h. Methanol was washed out with two final washes in 100% DCM (15min each) and finally the samples were cleared and stored in dibenzyl ether (Sigma-Aldrich) in 2 mL brown glass falcon tubes (Carl Roth) at RT until imaging (ideally during the following week or two).

Images were taken at Institut de la Vision (Paris) on an Olympus-Evident FV3000 laser scanning confocal microscope equipped with high-sensitivity GaAsP detectors. The objective was an Olympus UPLXAPO10X NA0.4 WD 3.1. The resulting images were analyzed on Imaris 9.1. Cranial nerves were individually reconstructed in 3D using the surface tool of the software, based on the neurofilaments staining.

### Probes

For *Galr1* and *Sim2* probes, primers were designed to amplify by PCR probe templates as the following: 5’-TCATTACGCTGGTAGTGTTTGG-3’ and 5’-GGCGGTGATTCTGAAGAAGAAG-3’ (Galr1); 5’-AGCGCAGCGAGGTCTAATATGCC-3’ and 5’-AGGAGTCGTACAGGGACATGTCC-3’ (Sim2.1); 5’-TGTCTCTGGACCAGGTATCCACC3’ and 5’-GGTAGTTGAGCAGCACGAAGGGC-3’ (Sim2.2). Then, the PCR fragments were ligated into a pGEM-T Easy Vector System (Promega), transformed into chemically competent cells and sequenced.

For *Alk* (NM_007439.2), *Ecel1* (BC057569.1) and *Rorb* (XM_036161552.1) probes, plasmids were constructed by GeneCust (21 rue de Chalmont, 45300 Boynes, France). All sequences (disponible upon request) were cloned into the pBluescript II SK+ vector and the resulting plasmids were verified by sequencing.

The other probes were: *Cart* (Clone Image ID #6817832), *Ebf3* (gift of Sonia Garel), *Eya1* (Clone Image ID #30539906), *Eya2* (Clone Image ID #3497245), *Islet1* (*74*), *Ntn1* (*42*), *Phox2b* (*15*), *Tbx20* (*75*), *VAChT* (Source BioScience, UK, 40129421 (CK3-a14) IMAGE clone), *Vip* (gift of Marie-Rose Hirsch) and *Zbtb16* (*42*), chicken *Sim2* (gift of Delphine Duprez).

For all probes, plasmids were digested by restriction enzymes and purified using a DNA Clean & Concentrator kit (Zymo Research). Antisense probes were synthesized with RNA polymerases and a DIG RNA labeling mix (Roche), and purified by the ProbeQuant G-50 micro columns kit (GE Healthcare). Probes were stored at –20°C.

### Antibodies

Primary antibodies used for the mouse experiments were mouse anti-2H3 (1:500, DSHB, AB_531793), rabbit anti-DsRed (1:500, TAKARA bio, 632496), sheep anti-Foxc2 (1:200, R&D Systems, AF6989), goat anti-Hand2 (1:100, R&D Systems, AF3876), mouse anti-Islet1/2 (1:100, DSHB, 39.4D5 & 40.2D6), rabbit anti-Islet1/2 (1:100, Abcam, AB20670), rabbit anti-Oprm1 (1:1000, Immunostar, 24216), rabbit anti-Phox2b (1:500, Jean-François Brunet), goat anti-Phox2b (1:100, R&D Systems, AF4940), GP anti-Phox2b (1:500, Jean-François Brunet), rabbit anti-Pitx2 (1:1000, Capra Science, PA-1020), rabbit anti-Pvalb (1:500, Swant, PV27), rabbit anti-Sox10 (1:250, Abcam, AB155279), goat anti-Sox10 (1:200, R&D Systems, AF2864), mouse anti-TUBB3 (Tuj1) (1:500, BioLegend, 801202), rabbit anti-TUBB3 (Tuj1) (1:500, BioLegend, 802001) and rabbit anti-VAChT (1:250, Synaptic systems, 139 103). <u>Note</u>: for αIslet1/2 mouse antibody only, antigen retrieval was performed by boiling the samples three consecutive times in 1X Sodium Citrate (Eurobio), in a microwave oven.

Primary antibodies used for the chicken experiments were rabbit anti-Phox2b (1:10000, Jean-François Brunet), GP anti-Phox2b (1:5000, Jean-François Brunet), mouse anti-Sox10 (1:250, Proteintech, 66786-1), mouse anti-TUBB3 (Tuj1) [Alexa Fluor 405] (1:500, R&D Systems, IC1195V) and rabbit anti-VeCadh (1:2000, Thierry Jaffredo).

All secondary antibodies were used at 1:500 dilution: donkey anti-goat 488 (Jackson Immunoresearch Laboratories, AB_2336933), donkey Anti-goat Cy3 (Jackson Immunoresearch Laboratories, AB_2340411), donkey Anti-goat Cy5 (Jackson Immunoresearch Laboratories, AB_2340415), donkey Anti-GP 488 (Jackson Immunoresearch Laboratories, AB_2340472), donkey Anti-GP Cy3 (Invitrogen, A-11073), donkey Anti-GP Cy5 (Jackson Immunoresearch Laboratories, AB_2340462), donkey Anti-mouse 405 (Invitrogen, A48257), donkey Anti-mouse 488 (Invitrogen, A-21202), donkey Anti-mouse Cy3 (Jackson Immunoresearch Laboratories, AB_2340813), donkey Anti-mouse Cy5 (Jackson Immunoresearch Laboratories, AB_2340820), donkey Anti-rabbit 488 (Jackson Immunoresearch Laboratories, AB_2313584), donkey Anti-rabbit Cy3 (Jackson Immunoresearch Laboratories, AB_2307443), donkey Anti-rabbit Cy5 (Jackson Immunoresearch Laboratories, AB_2340607), donkey Anti-sheep 488 (Jackson Immunoresearch Laboratories, AB_2340744), donkey Anti-sheep Cy3 (Jackson Immunoresearch Laboratories, AB_2315778) and donkey Anti-sheep Cy5 (Jackson Immunoresearch Laboratories, AB_2340730).

All secondary antibodies for immunochemistry experiments were used at 1:200 dilution: rabbit Anti-goat PK (Vector Laboratories, PK-6101), horse Anti-mouse PK (Vector Laboratories, PK-6102) and goat Anti-rabbit PK (Vector Laboratories, PK-4005).

### Counting (and statistics)

#### For Brn4::Cre;Phox2b^flox^ animals

All cells stained by α*Islet1/2* antibody in the caudal midbrain were considered as OMH neurons and counted, on a total of 4 WT and 5 *Brn4::Cre;Phox2bLox/Lox* embryos, sectioned by 2 series. Results are expressed as cells in OMH ±SD. The number of sections on which OMH cells were found were counted and expressed as sections in OMH ±SD. Statistical analysis of both graphs was performed using unpaired t test (GraphPad).

#### For Mesp1::Cre;Pitx2^flox^ animals

All cells stained by α*Sox10* or α*Phox2b* antibodies in the periocular region were considered as ciliary precursors and counted, on a total of 3 WT and 3 *Mesp1::Cre;Pitx2^lox/+^* conditional KO embryos (2 eyes for each embryo).

Statistical analysis was performed using unpaired t test (GraphPad). Results are expressed as number of cells ±SD.

### Single nuclei RNA-sequencing

#### Obtainment of neuronal cells

For the transcriptomic analysis of the four motor nuclei, three parts of the CNS comprising the OMH, Mo5 and Mo11+the spinal motor column were rapidly dissected from 6 *Phox2b::Cre;RosatdT* E13.5 embryos representing both sexes and placed in three 0.5 mL Eppendorf tubes.

For the transcriptomic analysis of autonomic ganglia, ciliary and sphenopalatine ganglia were rapidly dissected from 16 *Phox2b::Cre;RosatdT* E16.5 embryos representing both sexes and placed in two 0.5 mL Eppendorf tubes.

For both experiments, neuronal cells were then directly frozen in dry ice and stored at – 80°C until sent for sequencing at the Cancer genomic - Single cell & Spatial Transcriptomic platform of the Cancer Research Center of Lyon (CRCL) – UMR INSERM 1052 / CNRS 5286 / UCBL1.

#### Sample preparation

Nuclei were extracted using nuclei extraction buffer protocol (miltenyi biotec - 130-128-024) with minor modifications. Briefly, 1 mL of chilled lysis buffer (nuclei extraction buffer complemented with 0.2 U/µL RNAse inhibitor -RiboLock - Invitrogen) was added to each frozen sample and transfered in pre cooled gentle MACS C tube. Each tube was placed on gentleMACS octodissociator and the 4C_nuclei_1 program was applied. C tubes were rinsed with 1 mL lysis buffer and samples were then homogenized using a KIMBLE dounce homogenizer (10 strokes with pestle B). Samples were then filtered with 70µm pluriselect strainer and centrifuged 400g/5 min/4°C. Each pellet was then resuspended in 1 mL resuspension buffer, filtered through 40µm strainer, centrifuged and resuspended with 300µL resuspension buffer. Each sample was filtered at 20µm before counting on Luna FL automatic cell counter (Logos Biosystems).

#### Library construction and sequencing

Nuclei suspensions were loaded on GEM-X Single Cell 3’ Chip and encapsulated using the Chromium X to target around 20.000 nuclei per sample. snRNAseq libraries were produced following the manufacturer’s instructions and sequenced on Novaseq 6000 to reach around 40.000 reads/nuclei. Samples were demultiplexed using cellranger mkfastq (v7.0.1) and count matrix were generated using cellranger count (v9.0.0) using GRCm39-2024 as reference genome.

#### Bioinformatic analysis

##### Transcriptomic analysis of the four motor nuclei

To analyze the three samples (OMH, Mo5 and Mo11+somatic), we used Seurat version 5.4.0 to read, manipulate, assemble and normalize the datasets. For each sample, only droplets that expressed more than 1,300 genes, less than 8,000 genes and a percentage of mitochondrial genes below 3% were retained. This resulted in the selection of 24,257 OMH cells, 26,042 Mo5 cells and 25,194 Mo11+somatic cells. Then, concatenation and normalization of the three datasets were performed using the sctransform (SCT) method for which we fitted a Gamma-Poisson generalized linear model (‘glmGamPoi’ option).

Using the Seurat framework, we performed a PCA on the normalized dataset and we visualized all cells in two dimensions using the UMAP method on the first 20 components from the PCA. We clustered cells using the graph-based clustering method Louvain implemented in the Seurat framework, with a resolution of 0.5. This resulted in the formation of 30 clusters. From this UMAP, we selected one cluster (#12) based on the co-expression of *Chat* and *Islet1* (**Fig. S4A**). This resulted in the selection of 770 OMH cells, 730 Mo5 cells and 763 Mo11+somatic cells.

We then performed a novel PCA on those cells and visualized them in two dimensions using the UMAP method on the first 20 components from the PCA (**Fig. 2B**) and we clustered those motoneurons using Louvain, with a resolution of 1. This resulted in the separation of OMH, Mo5, Mo11 and spinal somatic motor neurons (each split in several clusters, not shown on **Fig. 2B**), recognized based on the provenance of cells and, in the case of the spinal cord, on the expression of *Phox2b* in Mo11 and not in somatic neurons We then identified gene expression similarities between the 4 motor nuclei in an unbiased way, i.e. by searching for genes that are expressed in any subset of the 4 motor nuclei but not its complementary subset, thus across 2^4 = 16 splits (among which 2 are meaningless: “none of them vs all” and “all of them vs none”). To find those genes, we used the function FindMarkers of Seurat using a logfc.treshold of 3.5 and a min.pct of 0.05 for evey split. Then, we ordered all the genes we found by p-value and we kept the top 100 genes (**Fig. 2C** and **Fig. S4B**).

##### Transcriptomic analysis of autonomic ganglia

To analyze the two samples (ciliary and sphenopalatine), we used Seurat version 5.3.0 to read, manipulate, assemble and normalize the datasets. For each sample, only droplets that expressed more than 1,300 genes, less than 8,000 genes and a percentage of mitochondrial genes below 3% were retained. This resulted in the selection of 30,200 sphenopalatine and 30,488 ciliary cells. Then, concatenation and normalization of the two datasets were performed using the SCT method for which we fitted a Gamma-Poisson generalized linear model (‘glmGamPoi’ option). Using the Seurat framework, we performed a PCA on the normalized dataset.

We selected neurons based on their mean expression of a set of neuronal marker genes (*Stmn2*, *Stmn3*, *Gap43* and *Tubb3*) and we excluded glial-containing doublets using glial markers (*Plp1*, *Ttyh1*, *Fabp7*, *Cryab* and *Mal*). Specifically, we selected cells with a mean neuronal marker SCT-normalized gene expression superior to a threshold of 1 and with a mean glial marker SCT-normalized gene expression inferior to 1. This resulted in the selection of 4,932 sphenopalatine and 544 ciliary neurons.

We visualized all neurons in two dimensions using the UMAP method on the first 50 components from the PCA and we clustered neurons using the graph-based clustering method Louvain implemented in the Seurat framework, with a resolution of 0.05 to keep the sphenopalatine as one cluster. This procedure defined 4 clusters (**Fig. 5A**): 1 corresponding to the ciliary ganglion, 1 to the sphenopalatine ganglion, and 2 others clusters which did not express *Phox2b*. Batch correction was not performed on account that the on the latter clusters were each composed of cells originated from both dissections/datasets.

We then searched for positive markers differentially expressed in sphenopalatine and ciliary clusters using a logfc.treshold of 4 and min.pct of 0.2 to keep only markers that discriminate the most the two clusters (**Fig. 5B**).

## Author Contributions

Conceptualization: JFB, MS

Methodology: PD, GC

Investigation: MS, MA, ZC, AB, PTL, PD, GC

Visualization: JFB, MA, MS

Funding acquisition: JFB, GC

Supervision: JFB

Writing – original draft: JFB

Writing – review & editing: JFB, MS

## Acknowledgments

We thank Eléonore Touzalin, Gwendoline Firmin and the animal facility of IBENS for managing the mouse colonies, the IBENS Imaging Facility (France BioImaging), Thierry Jaffredo for the gift of the antibody against chicken VECadh, Cyril Dégletagne and Guillaume Marcy for excellent help with single nucleus sequencing, Stephane Fouquet from Institut de la vision, for expert help with imaging whole mounts, Nathalie Spassky for access to an inverted microscope Zeiss® LSM 880 Airyscan™.

## Supplementary Information

**Fig. S1.**
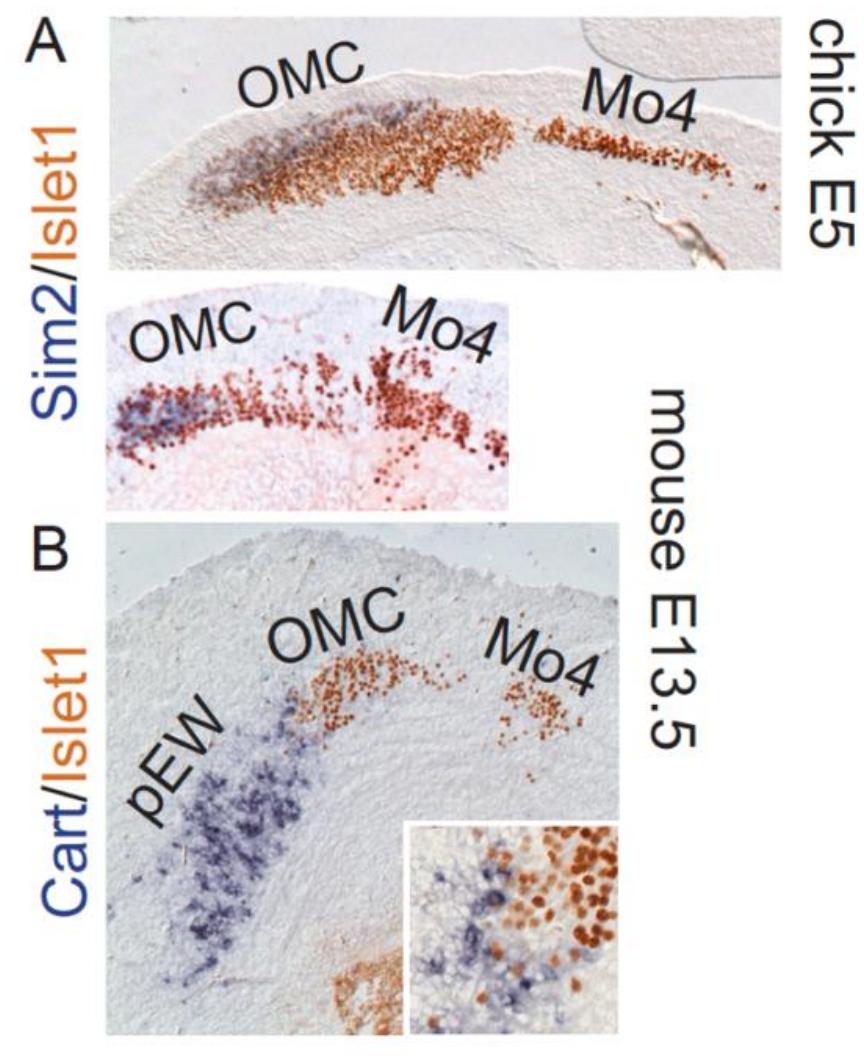
Expression of *Sim2* and *Cart* relative to the *Islet1* efferents of the midbrain. **(A)** Parasagittal sections through the midbrain of chicken or mouse embryos at the indicated stages, stained by combined in situ hybridization and immunohistochemistry with the indicated probes. A dorsal and anterior population of OMC expresses *Sim2* in chicken and a rostral subpopulation of OMC expresses *Sim2* in mouse **(B)** The *Cart*+ “centrally projecting Edinger-Westphal nucleus” or pseudo-EW is largely segregated from OMC. Inset: higher magnification of the border between the two nuclei. Mo4, trochlear nucleus; OMC, oculomotor complex; pEW, pseudo-EW.

**Fig. S2.**
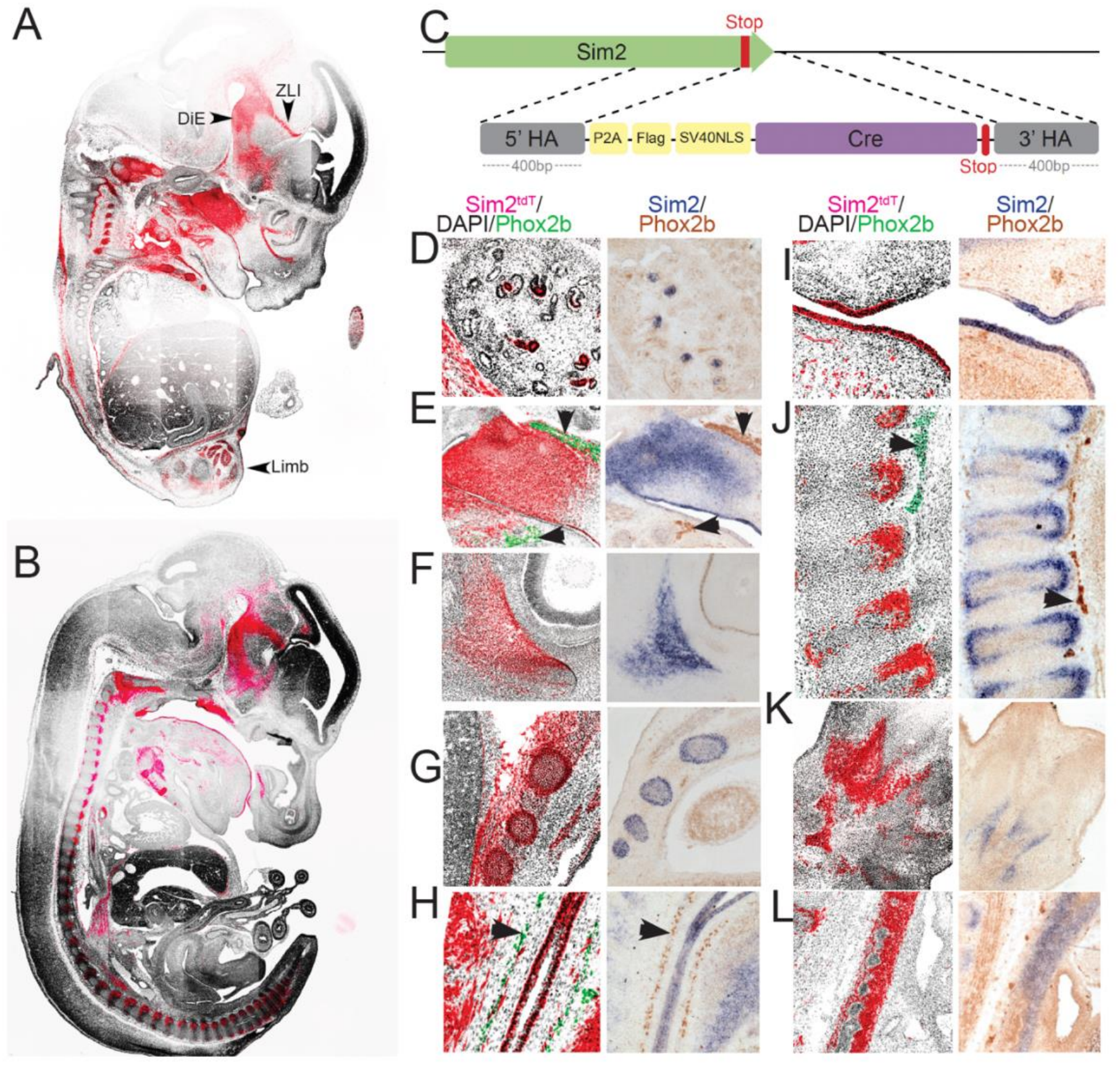
Atlas of the *Sim2::Cre* mouse. **(A, B)** Parasagittal sections of a *Sim2::Cre;Rosa^tdT^* embryo at E13.5. **(C)** Schematic of the *Sim2::Cre* construct. **(D-L)** Compendium of sites of *Sim2* expression, detected by the *Sim2::Cre* transgene (left) or by in situ hybridization (right). **(D)** kidney; **(E)** hard palate (arrowheads point to *Phox2b*+ sphenopalatine and submandibular ganglia); **(F)** inferior retroocular mesenchyme; **(G)** ribs; **(H)** esophageal epithelium (arrowhead points to *Phox2b*+ enteric neurons); **(I)** tongue and soft palate epithelium; **(J)** vertebrae (arrowhead points to a *Phox2b*+ sympathetic ganglion); **(K)** mesenchyme of the autopod; **(L)** trachea. DIE: diencephalon; ZLI: zona limitans intrathalamica.

**Fig. S3.**
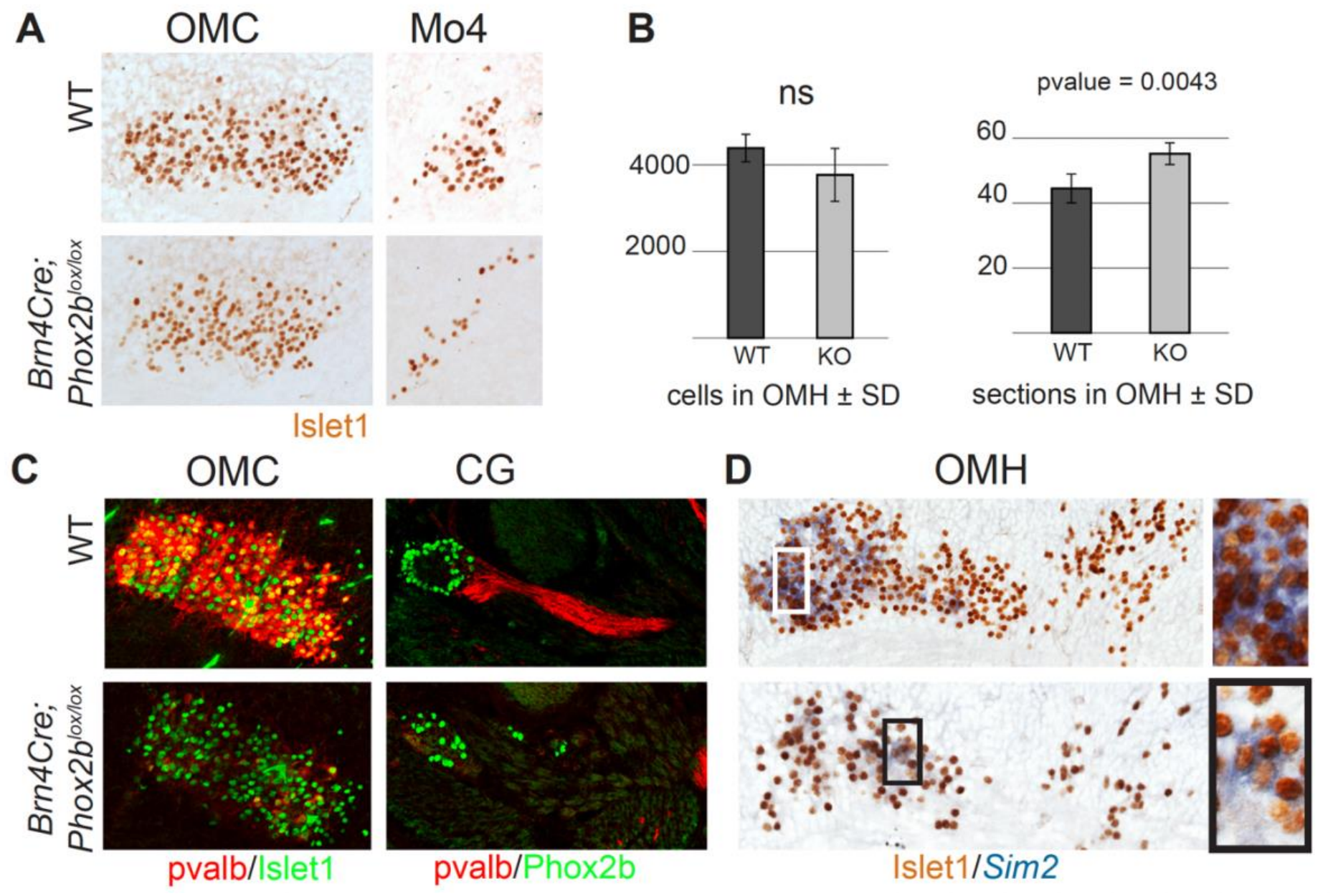
Phenotype of the OMH in *Brn4::Cre;Phox2b* KO. Parasagittal sections through the OMH and ciliary ganglion at E13.5 or E16.5 in embryos WT or *Brn4::Cre;Phox2b* KO, in which *Phox2b* is selectively deleted in the central nervous system; anterior is to the left. **(A, B)** Sections though the OMH at E16.5 and corresponding count of cells and number of sections on which OMH cells can be found. The number of neurons in the OMH is not significantly decreased in the *Brn4::Cre;Phox2b* KO, but they are spread over more sections, most conspicuously in Mo4. **(C)** Sections though the OMC and ciliary ganglion stained showing that parvalbumin is massively downregulated at E16.5 in the OMC of *Brn4::Cre;Phox2b* KO and undetectable in the branch of nIII that innervates the ciliary ganglion. **(D)** *Sim2* is downregulated at E13.5 in the anterior pole of the OMC in the mutants. Mo4, trochlear nucleus; OMC, oculomotor complex; OMH, oculomotor hub; CG, ciliary ganglion.

**Fig. S4.**
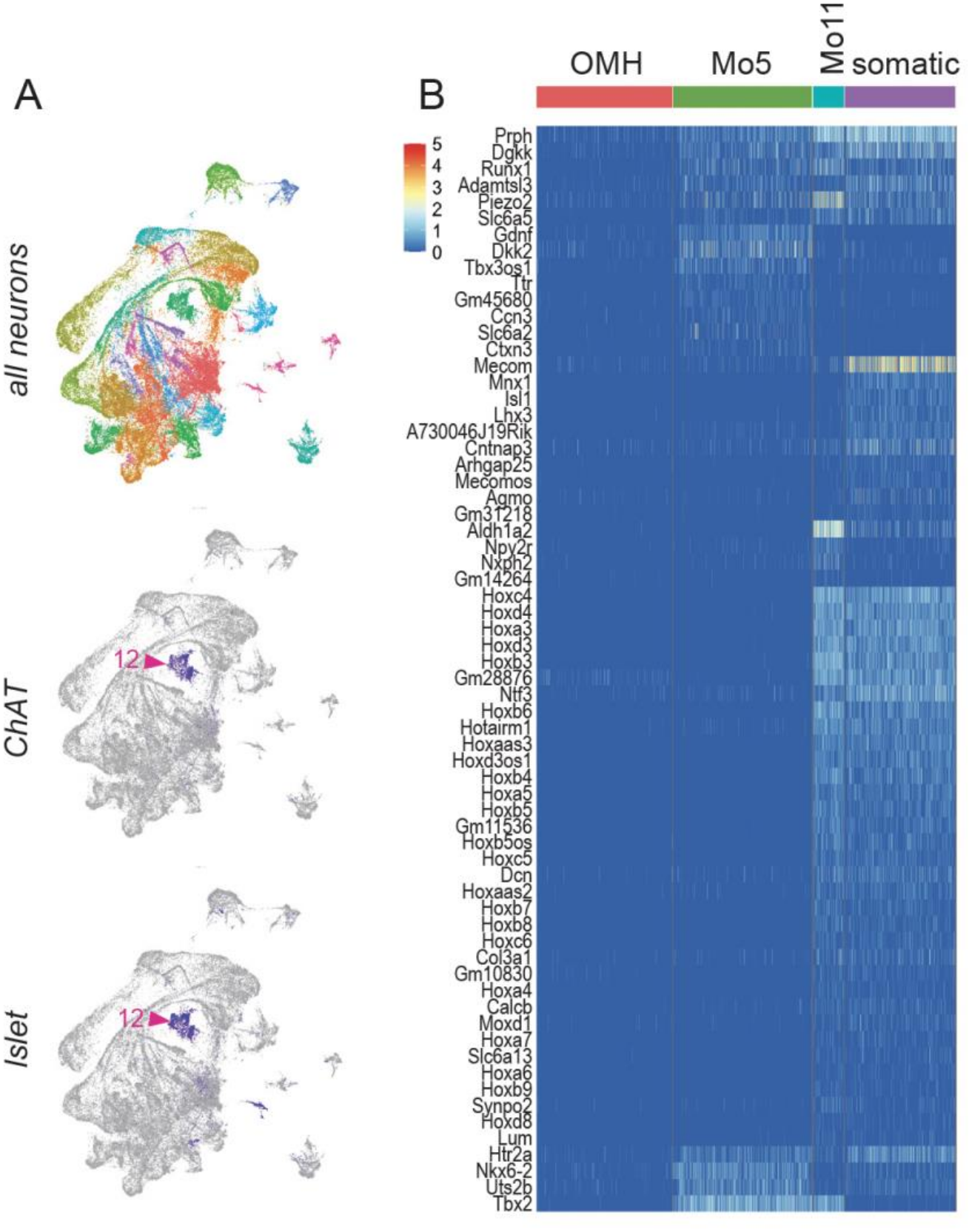
related to Fig. 2. **(A)** UMAP of all dissected neurons from the central nervous system, with visualization of cluster 12 (red arrowhead) which co-expresses *Islet1* and *ChAT*. **(B)** Top differentially expressed genes absent from the OMH. A surprising number of genes are shared by somatic motoneurons and Mo11 — which is branchiomotor (*1*) — most of which, however are *Hox* genes, probably reflecting their identical rostro-caudal coordinates.

**Fig. S5.**
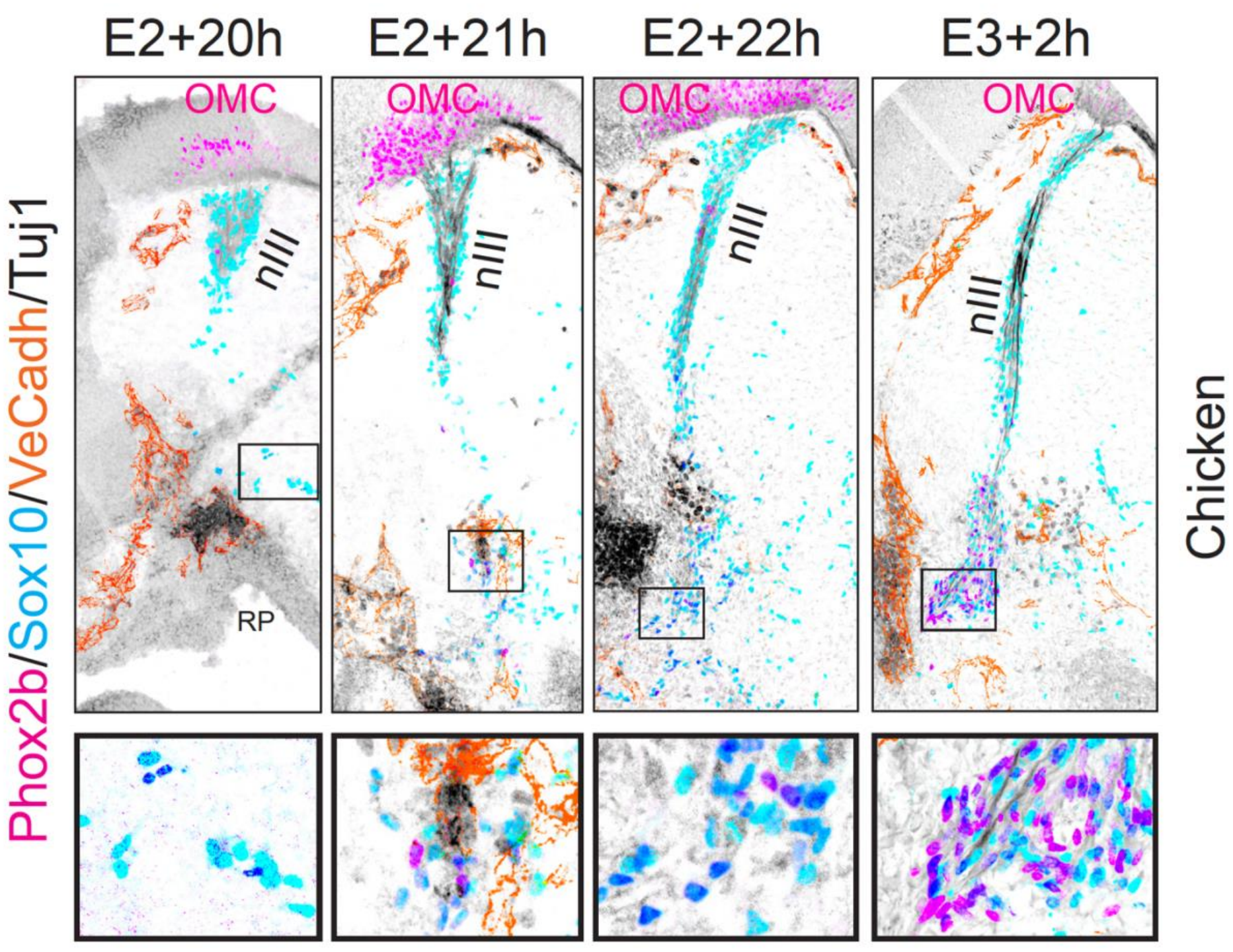
Precursors of the ciliary ganglion emerge ahead of the growing oculomotor nerve in chicken. Parasagittal sections through chicken embryos at the indicated developmental stages stained for the indicated markers. At E2+20h and E2+21h *Sox10*+ cells (cyan) a few of which start expressing *Phox2b* (purple) lie far ahead of nIII. The black signal close to these cells is a cross-reaction of the conjugated anti-Tubulin3 (*Tuj1*) antibody with blood cells. From E2+22h to E3+2h, nIII arrives close to these cells which have massively increased in numbers. *Sox10*/*Phox2b* cells emmeshed with nerve fibers could correspond to freely migrating cells overtaken by nerve fibers and/or Schwan precursors that switch on *Phox2b* at the nerve tip. OMC: oculomotor complex; nIII: oculomotor nerve; RP: Rathke’s Pouch.

**Fig. S6.**
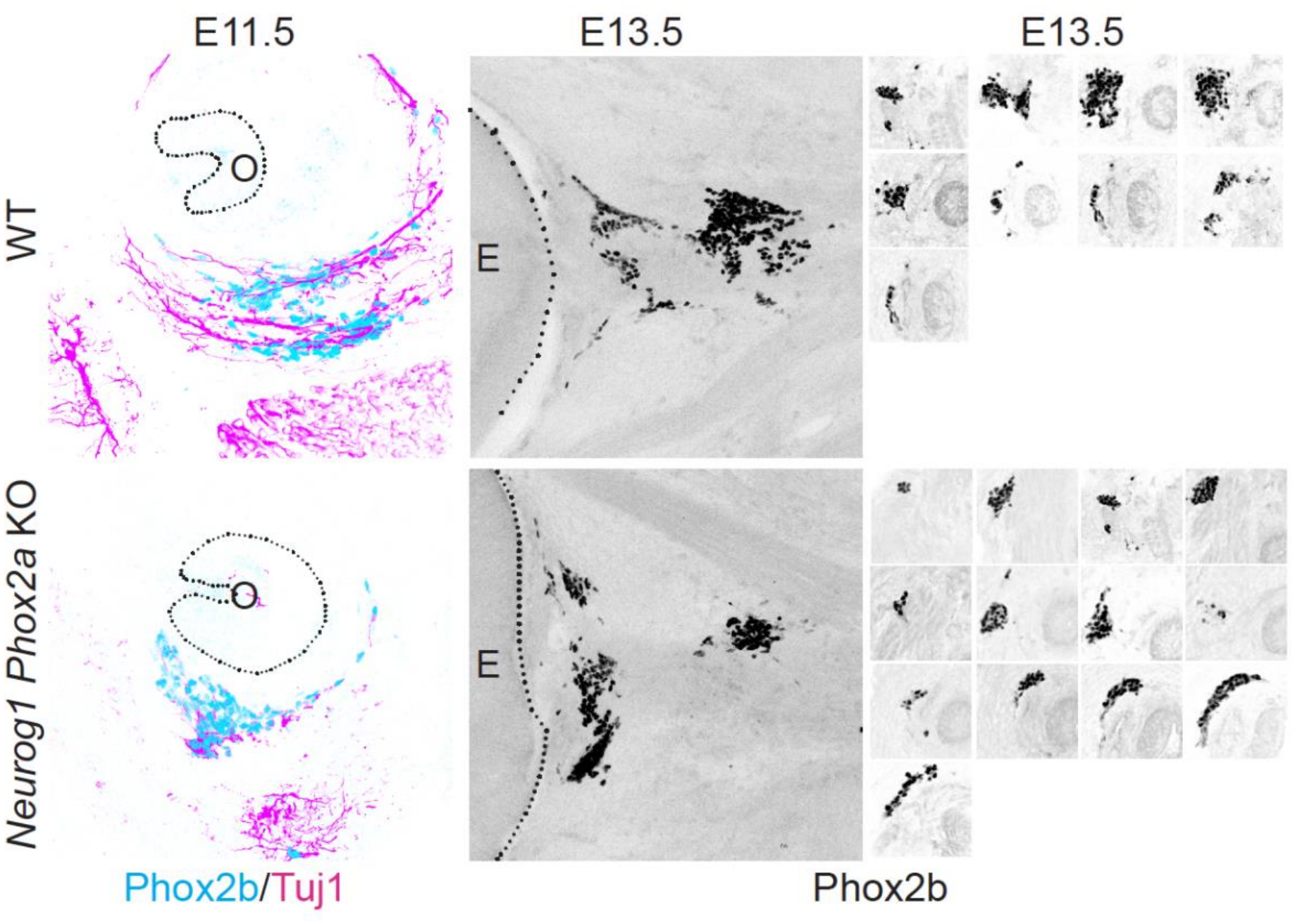
The ciliary ganglion develops in the absence of both oculomotor and ophthalmic nerves. (Left) Parasagittal section through the ciliary ganglion region at E11.5 in wild type embryos and *Neurog1*/*Phox2a* double KO where the ciliary ganglion is completely denervated (4/4 eyes in 2 animals). The residual b3-tubulin signal in the mutants comes from the ganglion cells themselves. **(Middle)** Horizontal thick section at E13.5 showing that the ganglion is partly displaced towards the eye (4/4 eyes in n= 2 animals). **(Right)** Complete series of parasagittal sections (thus orthogonal the previous panels) through E13.5 wild type and a mutant, confirming the less compact spatial distribution of ganglionic cells in the mutants (spread over 13 sections instead of 9) (6/6 eyes in n= 3 animals). O, optic vesicle; E, eye.

**Fig. S7.**
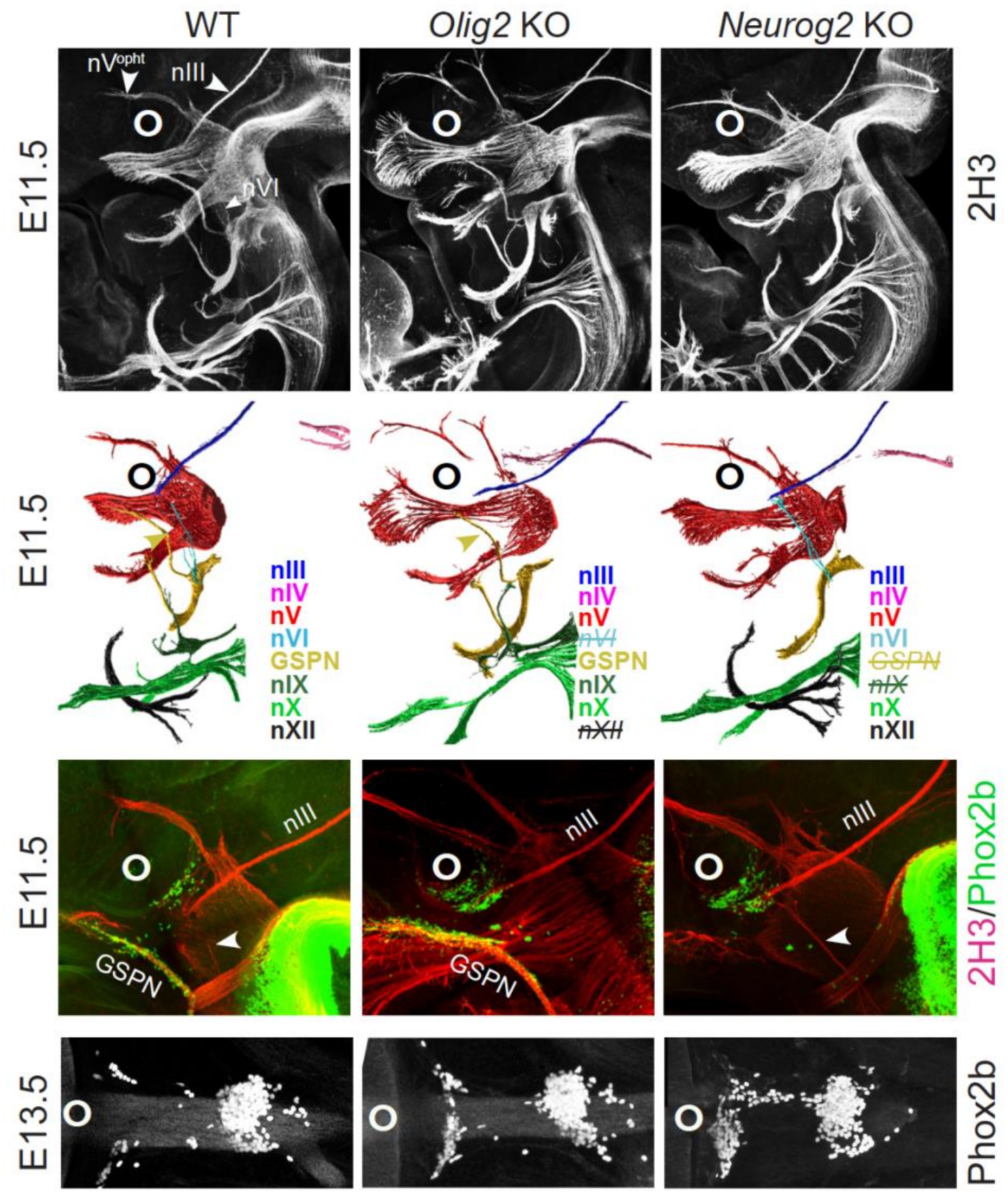
The ciliary ganglion develops in the absence the abducens or of the greater superficial petrosal nerve. Parasagittal section through the ciliary ganglion region at E11.5 in wild type embryos (same panels as in **Fig. 4**) and *Olig2* or *Neurog2* mutants. Arrowhead: nVI (abducens nerve).

**Fig. S8.**
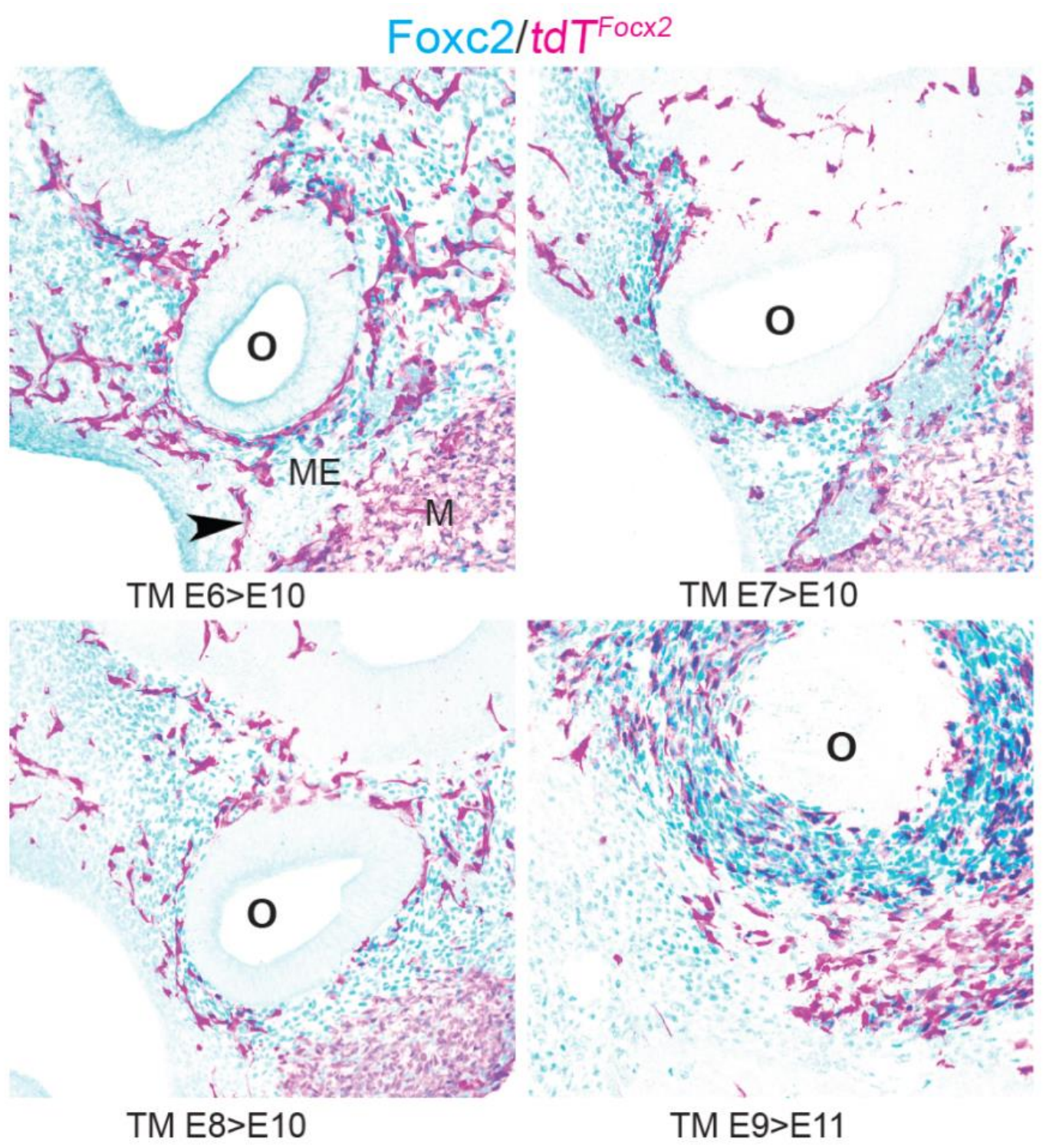
The *Foxc2::Cre^ERT2^* mouse developed by (*2*) does not reproduce *Foxc2* expression in the ectomesenchyme. Parasagittal sections through the head of *Foxc2Cre^ERT2^;Rosa^tdT^* embryos, after injection of tamoxifen (TM) at E6.5 through E9.5, and analyzed at E10.5 or E11.5 as indicated, labeled for endogenous *Foxc2* or *tdT* expressed from the Foxc2 locus. The *tdT* reporter is expressed in the *Foxc2*+ retro-ocular mesoderm (M) and endothelial cells lining the blood vessels throughout the head mesenchyme (arrowhead), but not in the *Foxc2*+ neural crest-derived ectomesenchyme (ME). O, optic vesicle.

**Fig. S9.**
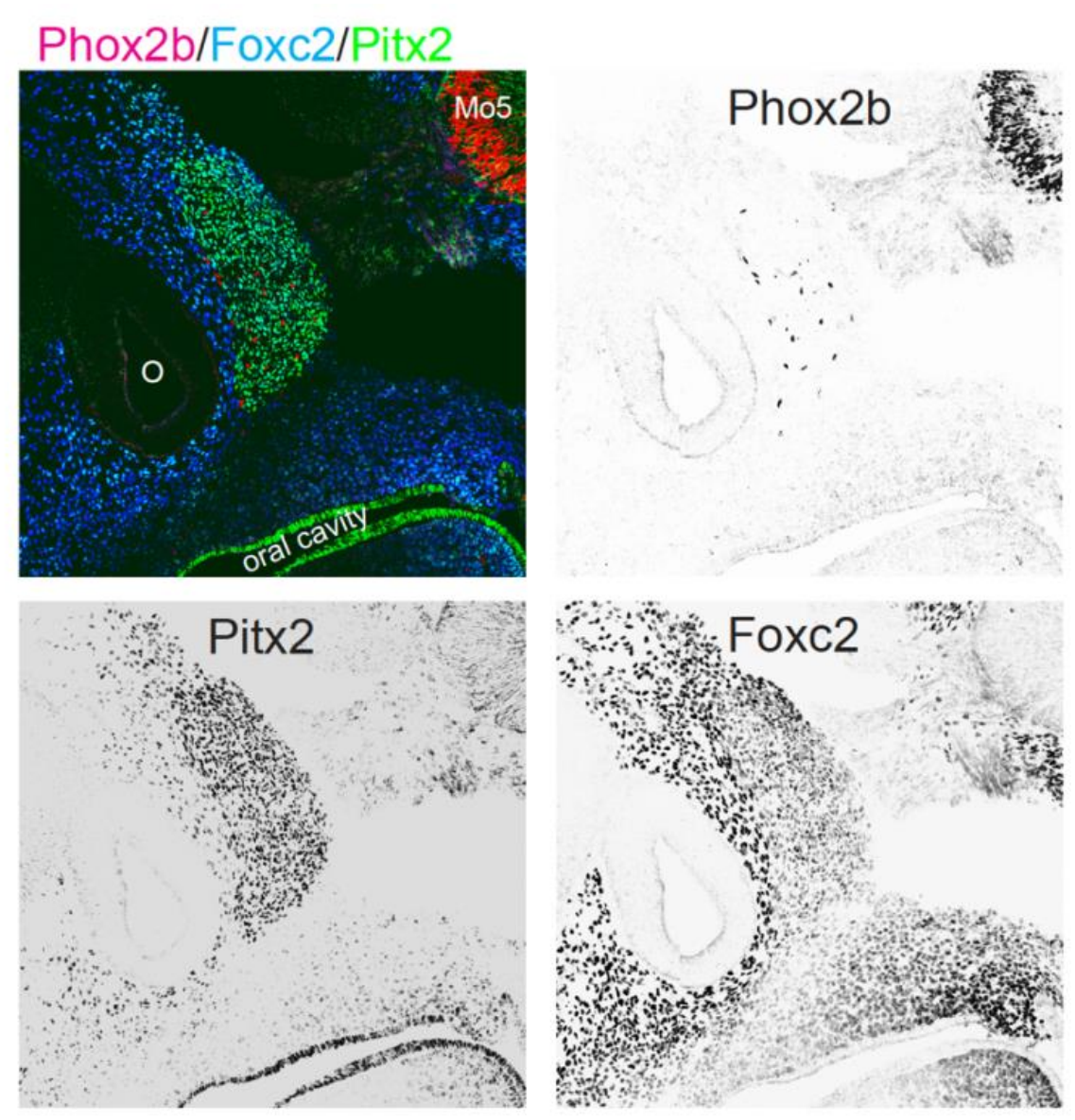
Ciliary ganglion precursors are contained in the extraocular muscle anlage. Parasagittal section thought the optic vesicle (O) at E10.5, stained for the indicated markers. All *Phox2b*+ cells are inside the *Pitx2^High^* anlage of the extraocular muscles, many of them at the anterior border with the *Foxc2*+ mesenchyme. Note the weak expression of *Pitx2* in the mesenchyme. Mo5: trigeminal motor nucleus.

**Fig. S10.**
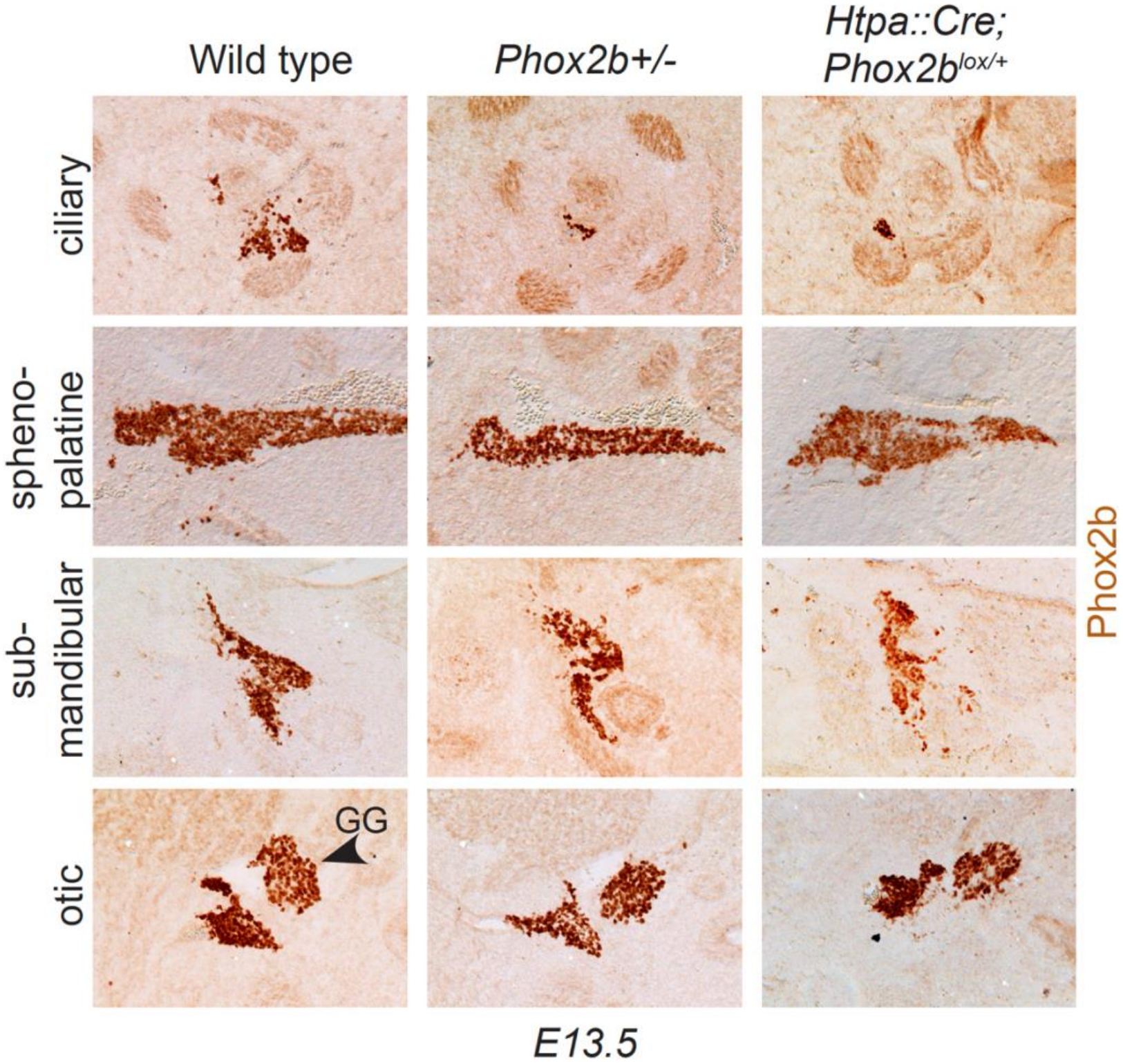
The ciliary ganglion displays a unique haploinsufficiency for *Phox2b*. Immunohistochemistry for *Phox2b* on parasagittal cryosections of E13.5 mouse embryos of the indicated genotypes. GG: geniculate ganglion.

**Fig. S11.**
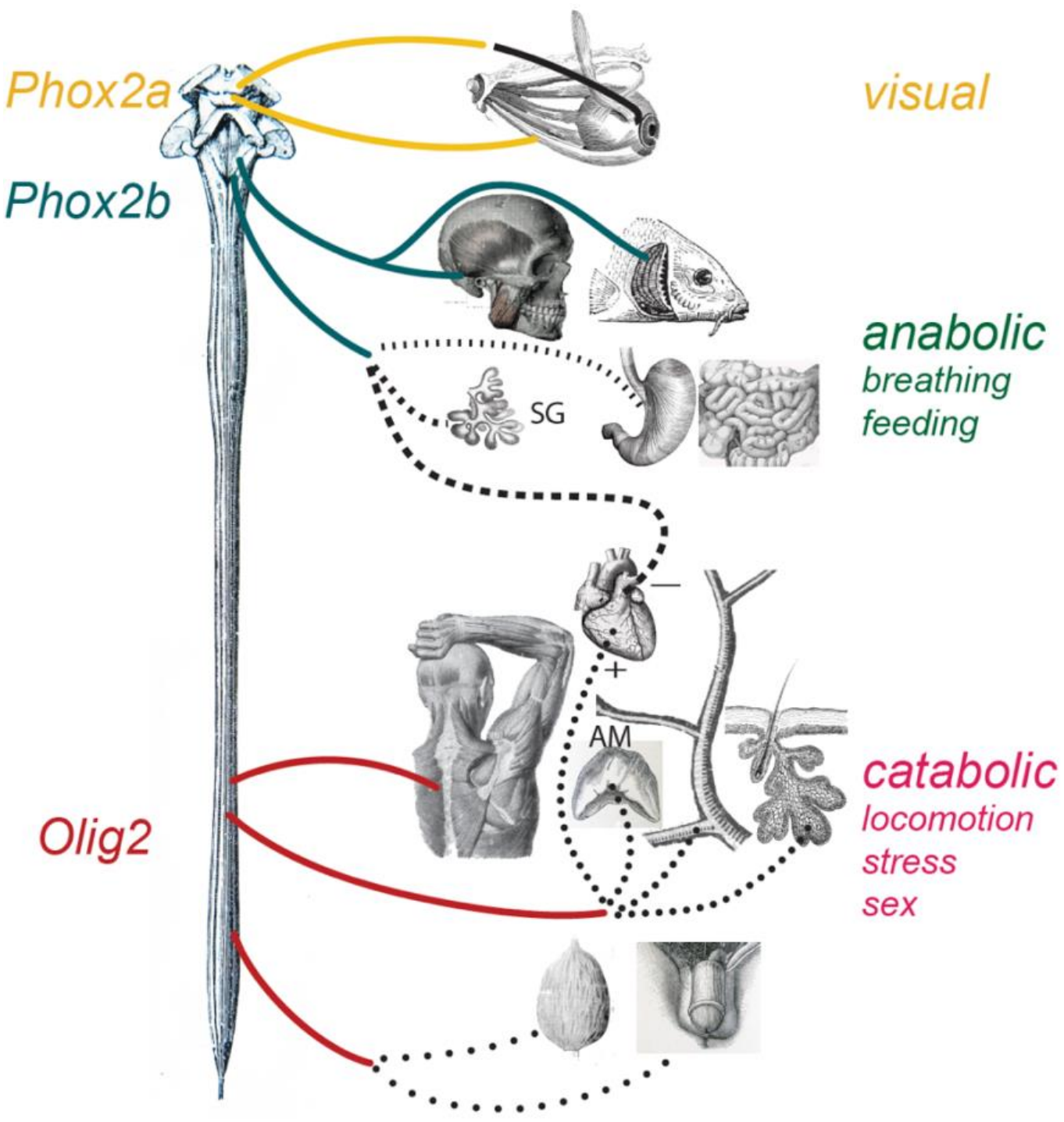
Classification of all efferents of the vertebrate on the basis of genetic signatures: 3 principal types of efferents (color coded) occupy respectively the midbrain, hindbrain and spinal cord, and depend respectively on *Phox2a*, *Phox2b* and *Olig2* (see (*1*) for full genetic signatures). Each type comprises neurons to muscles (direct efferents) and to ganglia (indirect efferent). Parcellation at lower hierarchical levels is demonstrated for the spinal cord, and partially for the hindbrain. The ganglia are genetically unrelated to the central neurons and fall in several classes (coded by black and white continuous or stippled or dotted lines with various spacings). The pelvic ganglion is distinct from, but genetically affiliated to sympathetic ganglia (*3*); the ciliary ganglion is in a class by itself (this study); the enteric, lacrimo-salivary and most likely the cardiac diverge extensively. At each of the 3 levels, direct and indirect efferents participate in related broad physiological functions: visual for the midbrain, restorative of the interior milieu (anabolic) for the hindbrain, and enabling actions in the environment (catabolic) for the spinal cord. The heart is a rare incontrovertible example of antagonistic interaction between two of the 3 outflows (see discussion in (*1*) and (*4*)). Of note, direct efferents for breathing have shifted from the hindbrain (as per the schematic) to the spinal class (not represented) at the transition from water to land, at the same time that their exclusive anabolic function (breathing) became compounded by a catabolic one (i.e. vocalization and sniffing). In this genetic classification, the “autonomic nervous system” disappears as a category. AM: adrenal medulla; SG: salivary gland.

